# A functional genetic screen of neuropeptides for vertebrate longevity

**DOI:** 10.64898/2026.12.07.771695

**Authors:** Ravi D. Nath, Claire N. Bedbrook, Daniel Heinzer, Felix Boos, Rogelio Barajas, Karl Deisseroth, Anne Brunet

## Abstract

Aging causes systemic decline and leads to an increased probability of disease. Identifying new strategies to promote healthy aging is essential to counter age-related dysfunction and disease. Small peptides are exciting candidates for the systemic regulation of aging. However, the long timescale and complexity of vertebrate aging have made the discovery of new longevity peptides challenging. Here we used a naturally short-lived vertebrate, the African killifish, to conduct the largest screen of vertebrate longevity to date. We focused on 22 neuropeptide-encoding genes that are conserved in humans, because neuropeptides regulate key physiological processes—such as sleep, metabolism, and stress—that influence long-term health. Notably, we discovered six neuropeptide genes that, when mutated, regulated lifespan. We focused on Neuromedin U because mutation of this gene resulted in the largest lifespan extension in our screen. We discovered that Neuromedin U mutants were behaviorally youthful and exhibited changes to growth, metabolism, and inflammation pathways, all of which may coordinate its impact on lifespan. These results highlight the power of the killifish for screening vertebrate lifespan and reveal that neuropeptides may represent an important class of vertebrate longevity factors.

## Introduction

Aging leads to an increased risk of debilitating diseases, including neurodegenerative disorders, heart disease, and cancer^1,2^. Identifying new strategies to promote healthy aging is essential to counter age-related decrepitude and diseases. Aging is a systemic process characterized by the functional decline of all organs throughout the body. Secreted peptides represent promising candidates to act on many organs simultaneously and improve general health^1,3–15^. Secreted peptides have major therapeutic potential, as illustrated by the successful development of compounds targeting glucagon-like peptide 1 (GLP1) to treat obesity, diabetes, and potentially other conditions^16–18^. Among secreted peptides, neuropeptides are known to regulate behaviors important for short-term homeostasis, including feeding, energy balance, stress response, and sleep^19–30^. Neuropeptides can act not only locally in the central nervous system but also at a distance via neural and endocrine pathways, including signaling through the peripheral nervous system, the hypothalamic–pituitary axis, and gut–brain communication networks^31–33^. Emerging evidence also indicates that some neuropeptides can interact with the immune system^34–37^. Previous work indicates that modulating specific neuropeptides can extend lifespan in invertebrates and vertebrates^9,11–14,33,38–40^, and that some of these peptides (e.g. neuropeptide F in *Drosophila*) can regulate lifespan by influencing peripheral organs through endocrine signaling^14,41,33^. Identifying additional neuropeptides that extend vertebrate lifespan is critical to understand how to affect physiological states over long timescales and to uncover new types of interventions that promote health. However, a systematic whole-lifespan screen of the impact of neuropeptides on vertebrate longevity has not been possible.

Identification of systemic peptides that regulate vertebrate lifespan has been hampered by a challenge of scale, as mice have a relatively long lifespan (∼3 years). Consequently, no genetic screens for lifespan—even targeted ones—have been performed in mice. The African killifish *Nothobranchius furzeri* (*N. furzeri*) is a short-lived vertebrate species that has a naturally compressed life—with sexual maturation, adulthood, and aging occurring within its 4- to 6-month median lifespan^42–50^. During this short lifespan, killifish recapitulate key aspects of human aging, including decreased mobility^51,52^, disrupted circadian rhythms, and neurodegeneration^42,44–48,51^. As a vertebrate, the killifish shares brain structures (including the hypothalamus), behaviors (such as sleep), an endocrine system, and an immune system (innate and adaptive) with mammals^53,54^. Critically, the killifish is a genetically tractable model with efficient CRISPR/Cas9 genome engineering^55–57^. While the killifish has shown promise for the identification of specific conserved genes that extend lifespan^57–60^, this system has not yet been used for a genetic screen for lifespan.

Here we leverage the scalable genetics and compressed lifespan of the African killifish to screen the functional impact of mutations in neuropeptide-encoding genes on vertebrate lifespan. We discovered multiple neuropeptide genes that, when mutated, modulated lifespan, highlighting the power of the killifish for screening vertebrate lifespan and revealing that neuropeptides are an important class of vertebrate longevity factors. We further characterized the functional impact of one lifespan-extending neuropeptide knockout and discovered specific functions on behavior, metabolism, and inflammation pathways that may coordinate its potent impact on lifespan.

## Results

### A genetic screen of vertebrate lifespan

To examine the role of neuropeptides in the regulation of aging and longevity, we built a library of neuropeptide mutant animals. We focused on “classical neuropeptides” expressed in neurons in mammals and conserved between killifish and humans^61^. Of these, we selected 22 neuropeptides involved in a wide range of homeostatic behaviors and physiological states (feeding/satiety, sleep/circadian regulation, social behavior, stress, pain, growth, reproduction, and immune function^19–30,61^) that, unless otherwise noted, were present as single-copy genes in *N. furzeri* (**Fig. 1a**, **Supplementary Table 1**). Among the remaining conserved neuropeptides, 25 were also present as single-copy genes in *N. furzeri*, while 17 were duplicated or exhibited complex homology (**Supplementary Table 1**). Thus, our library of neuropeptide mutants represented approximately one-third of the conserved classical neuropeptides and encompassed neuropeptides involved in a broad range of critical homeostatic behaviors and physiological states.

**Figure 1.**
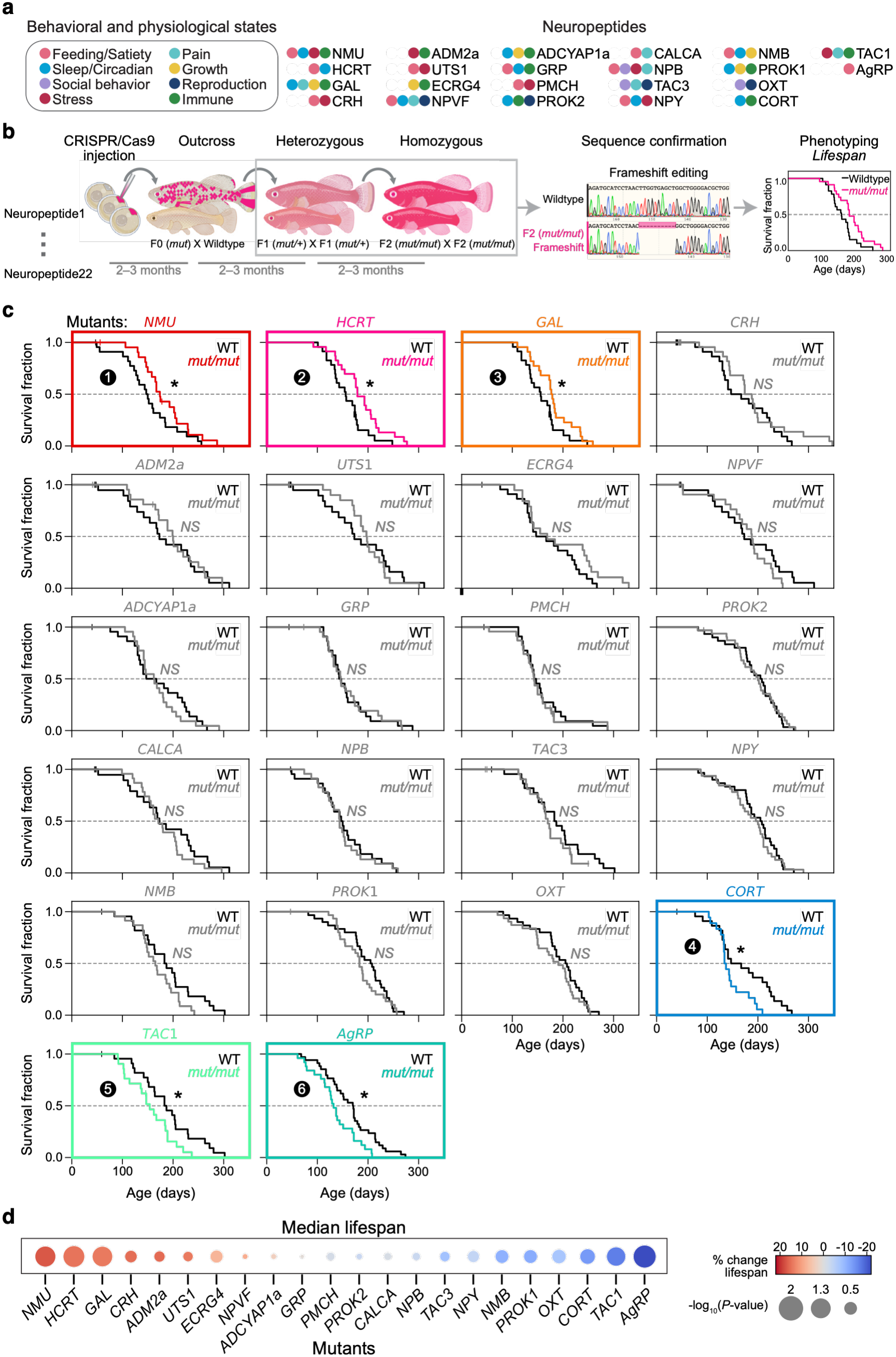
A functional genetic screen of neuropeptide-encoding genes identifies novel modulators of vertebrate lifespan. **a**, The selected 22 killifish neuropeptide-encoding genes that are expressed in neurons and conserved in humans. Each neuropeptide has pleiotropic impacts on behaviors and physiological states, indicated by colored filled circles. Neuropeptides are ordered by the impact of their knockouts on lifespan (see below). **b**, Killifish embryos at the 1-cell stage were injected with Cas9 protein and guide RNA targeting a single neuropeptide-encoding gene upstream of the functional peptide. F0 embryos were bred to adulthood and then outcrossed to wildtype animals. Frameshift mutation was confirmed in F1 progeny by PCR amplification and sequencing near the gRNA cut site (**Supplementary Table 1**). Edited heterozygous F1 embryos carrying the same mutation were bred to generate homozygous F2 animals. The F2 homozygous animals were used to generate a large cohort to screen both animal length (**Extended Data Fig. 1**) and lifespan. **c,** Lifespan was assessed for each mutant genotype (colored or gray line) compared with its matched wildtype control (WT; black). Unless otherwise noted (**Supplementary Table 2**), at least n = 23 male animals per genotype were enrolled for lifespan assessment. Due to the large number of genotypes tested, we performed lifespan screening in multiple cohorts. In each cohort, we enrolled an age-matched wild-type control group and 2–5 different neuropeptide-knockout genotypes (**Supplementary Table 2**). Bold colored blocks, numbered 1 through 6, highlight mutant lifespans that exhibited a statistically significant difference compared to wildtype lifespans. Asterisks indicate *P* < 0.05 by either Wilcoxon or log-rank (Mantel–Cox) test versus wild type; NS, *P* ≥ 0.05 by both tests. The Wilcoxon test emphasizes earlier events, whereas the log-rank test evaluates the full survival curve. Wilcoxon *P*-values for *NMU* (*P* = 0.04), *HCRT* (*P* = 0.03), *GAL* (*P* = 0.04), *CORT* (*P* = 0.2), *TAC1* (*P* = 0.06), and *AGRP* (*P* = 0.02) mutants. Log-rank Mantel-Cox test *P*-values for *NMU* (*P* = 0.08), *HCRT* (*P* = 0.02), *GAL* (*P* = 0.07), *CORT* (*P* = 0.03), *TAC1* (*P* = 0.04), and *AGRP* (*P* = 0.008) mutants (see **Supplementary Table 3** for all statistics). Small vertical notches crossing the main lifespan lines indicate censored animals (see also **Supplementary Table 2**). **d**, Neuropeptide mutants’ impact on median lifespan relative to matched wildtype. *P*-values were determined using Wilcoxon test (see **Supplementary Table 3** for all statistics).

We mutated these 22 neuropeptide genes in the killifish using CRISPR/Cas9 and gene-specific guide RNAs designed to disrupt the functional part of the prepropeptide. Injected larval fish (F0) were screened for deletions that resulted in a frameshift, selected F0 fish were outcrossed for 1–2 generations, and the progeny were used to generate a homozygous line (*mut*; **Fig. 1b**). The genotype of homozygous mutant animals was confirmed by PCR amplification and sequencing of the targeted genomic loci. Unless otherwise noted, we selected mutants with frameshifts in the region encoding the prepropeptide, thereby resulting in early stop codons even before the neuropeptide itself (**Supplementary Table 1**, see also **Fig. 2i** for transcript analysis of one of the mutants). This approach provided us with a library of 22 killifish mutants homozygous with a frameshift mutation in each of the human-conserved neuropeptide-encoding genes.

**Figure 2.**
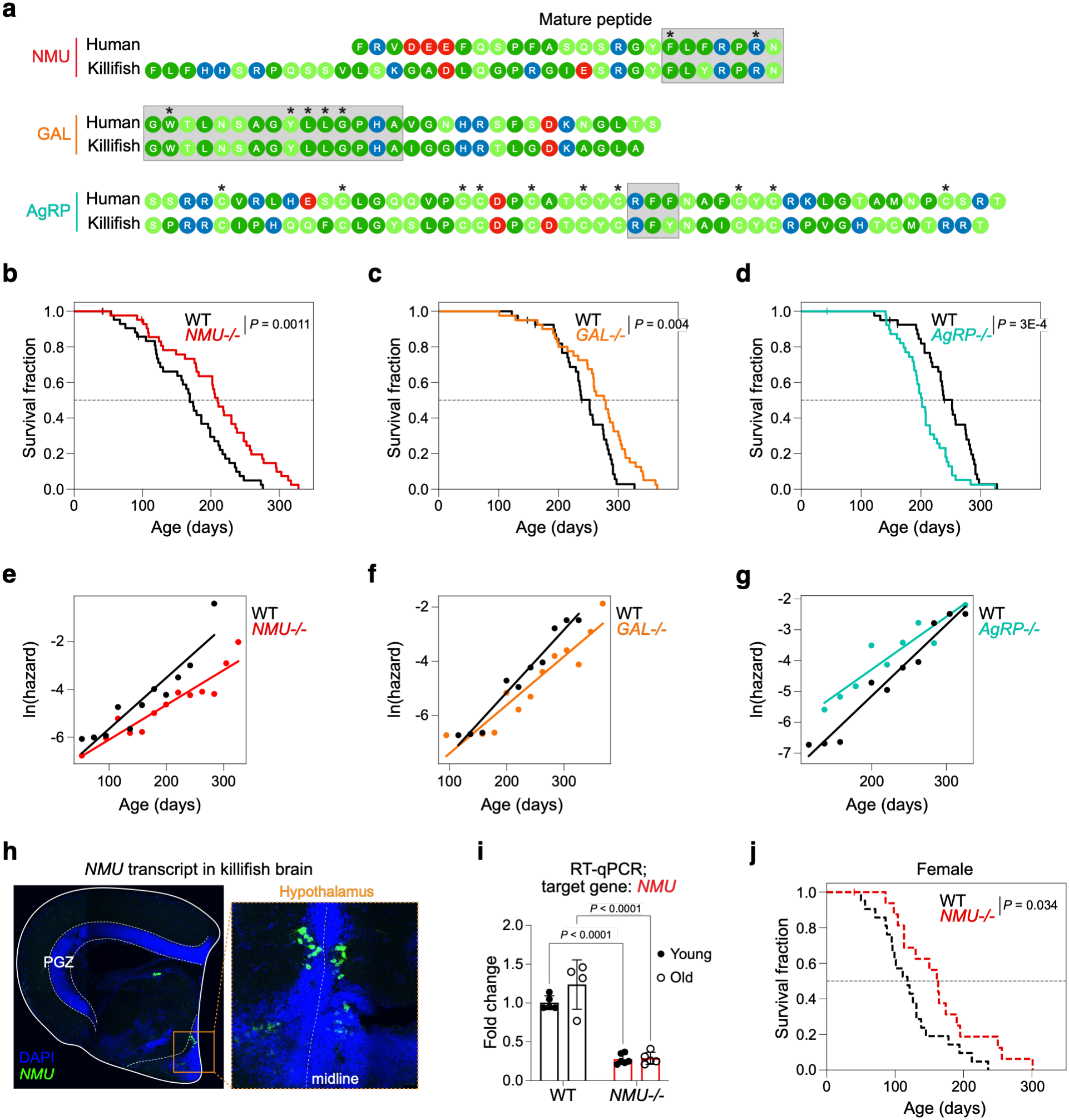
Human conserved neuropeptides whose loss impacts lifespan. **a**, The killifish predicted NMU peptide sequence, GAL peptide sequence, and AgRP peptide sequence are well conserved with the human mature peptide. Gray boxes highlight key functional regions of each peptide (NMU, C-terminal receptor-binding motif; GAL, N-terminal receptor-binding region; AgRP, RFF receptor-binding motif). Asterisks denote critical residues for peptide function. Amino acids are color coded by type: blue, basic; red, acidic; green, non-polar; light green, polar^86^. Functional validation of the impact of *NMU* knockout (**b**), *GAL* knockout (**c**), and *AgRP* knockout (**d**) on lifespan (**Supplementary Table 4**) of male animals. *NMU* knockout resulted in a 21% median lifespan extension (*P* = 0.0011 log-rank Mantel–Cox test; n = 43 wildtype; n = 43 *NMU* knockout). *GAL* knockout resulted in a 9% median lifespan extension (*P* = 0.0038 log-rank Mantel–Cox test) and *AgRP* knockout resulted in a 20% median lifespan shortening (*P* = 0.0003 log-rank Mantel–Cox test; n = 40 wildtype; n = 40 *GAL* knockout; n = 40 *AgRP* knockout). Vertical markers indicate censored animals. *P*-values represent log-rank Mantel–Cox test. Note that the *GAL* knockout and *AgRP* knockout cohorts were done together with the same wildtype control cohort for comparison. Natural logarithm of the estimated hazard as a function of age comparing wildtype and *NMU* knockout (**e**), *GAL* knockout (**f**), and *AgRP* knockout (**g**) animals. Hazard estimates were calculated in 20-day age bins. Solid lines indicate linear least-squares regression fits for each genotype. See also **Extended Data Fig. 2b** for bootstrap sensitivity analysis of binning choices. **h**, *In situ* hybridization (via Hybridization Chain Reaction, HCR) of coronal brain section of an adult (1.5-month old) wildtype female animal showing the *NMU* transcript (green) expressed in the periventricular hypothalamus, as well as another population underneath the periventricular gray zone (PGZ). Panel zooming in on the hypothalamus shows a sparse population of neurons expressing the *NMU* transcript on both sides of the brain’s midline. **i**, *NMU* frameshift mutation results in a functional gene knockout by quantitative PCR (qPCR) of the *NMU* transcript. RNA was harvested from the brains of 2-month (young) and 4-month (old) old wildtype (WT) and *NMU* knockout males for qPCR (n = 5 wildtype young; n = 4 wildtype old; n = 6 *NMU* knockout young; n = 5 *NMU* knockout old). Data are mean +/- s.d.; each dot represents an individual animal. Statistical significance was determined using a two-way ANOVA with genotype and age as factors, followed by Bonferroni-corrected comparisons between *NMU* knockout to wildtype animals at each age. *NMU* transcript levels did not significantly differ between young and old wildtype (*P* = 0.25 determined using Mann–Whitney test). **j**, *NMU* knockout extends the lifespan of female animals (37% median lifespan extension; *P* = 0.034 log-rank Mantel–Cox test; n = 21 wildtype; n = 17 *NMU* knockout).

We determined if mutation of each of these 22 neuropeptide genes could exert a functional impact on vertebrate lifespan (**Fig. 1c**). To this end, we used our established robust protocol for large-scale screening of lifespan in killifish^62^. Due to the large number of genotypes tested, we performed lifespan screening in multiple cohorts. In each cohort, we had an age-matched wildtype control group and 1–4 different neuropeptide mutants. Unless otherwise noted, we enrolled at least 23 animals per genotype per cohort for lifespan assessment. We ran 8 lifespan cohorts with a total of 731 animals (**Supplementary Table 2**). For screening, we focused on male killifish (see **Fig. 2j** for lifespan in females).

Measuring the impact on lifespan of the different killifish mutants compared with their matched wildtype controls, we found that mutation of three neuropeptide genes resulted in significant lifespan shortening: *Agouti-related protein* (*AgRP*), *Cortistatin* (*CORT*) and *Tachykinin 1* (*TAC1*) (median lifespan shortening of 14%–23%, *P* < 0.05 determined using log-rank Mantel-Cox test; **Supplementary Table 3**; **Fig. 1c,d**, see also **Fig. 2d** for independent lifespan repeats for *AgRP* mutants). Interestingly, we observed that mutations of three neuropeptide genes–*Neuromedin U* (*NMU)*, *Galanin* (*GAL)*, and *Hypocretin* (*HCRT*)–led to lifespan extension compared with matched wildtype controls (median lifespan extension of 14%–17%, *P* < 0.08 determined using log-rank Mantel-Cox test and *P* < 0.05 determined using Wilcoxon test; **Supplementary Table 3**; **Fig. 1c,d**, see also independent lifespan repeats for *NMU* mutants [**Fig. 2b**; **Extended Data Fig. 9b**] and *GAL* mutants [**Fig. 2c**]). For the *NMU* mutant lifespan, two early deaths in the wildtype cohort contribute to the strength and statistical significance of the observed survival difference, underscoring the importance of testing the *NMU* lifespan phenotype in independent and larger cohorts (see **Fig. 2b**; **Extended Data Fig. 9b**). Thus, our screen identifies 6 out of 22 neuropeptide mutants that modulate lifespan, with 3 of these showing lifespan extension.

In addition to screening for longevity, we tested animal size at sexual maturity. In other species, a reduced body size at sexual maturity is often associated with lifespan extension^63,64^. Quantifying the body length of each animal revealed a modest but trending negative correlation between body length at sexual maturity and lifespan (Spearman correlation = −0.15; *P* = 0.054; **Extended Data Fig. 1c**), consistent with results in mammals^63,64^. Five neuropeptide mutants resulted in significant changes in body length, with three mutants, *NMU*, *GAL*, and *Adrenomedullin 2a* (*ADM2a*), having shorter body length, and two mutants, *Urotensin-1* (*UTS1*) and *Neuromedin B* (*NMB*), having longer body length (**Extended Data Fig. 1a**). *NMU* and *GAL* mutants were both long-lived and smaller in length, with the effect size for *NMU* being greater in both cases (**Fig. 1c, Extended Data Fig. 1a,b**). However, not all mutants that were smaller were long-lived (**Extended Data Fig. 1b**). The *ADM2a* mutant was smaller in stature but did not exhibit significant lifespan extension. In addition, *UTS1* and *NMB* mutants were larger in stature but did not show significant lifespan shortening (although *NMB* mutants exhibited a trending lifespan shortening of 11%, *P* = 0.104 determined using log-rank Mantel-Cox test). Thus, size is not always associated with lifespan in neuropeptide mutants.

Overall, we screened a total of 22 neuropeptide-encoding gene mutants for impact on lifespan and found six genes that, when mutated, impacted lifespan (either shortening or extending). The results of the screen suggest that neuropeptides represent a promising class of longevity-regulating molecules.

### Replication of lifespan-extending and lifespan-shortening knockouts

A critical step is to determine whether the lifespan phenotypes of neuropeptide knockouts identified in the screen replicate in larger cohorts. We therefore independently assessed the lifespan of three of these neuropeptide mutants–*NMU* knockout, *GAL* knockout, and *AgRP* knockout–in male killifish (**Extended Data Fig. 2a**). The NMU, GAL, and AgRP neuropeptides showed clear conservation between killifish and humans, including regions that are critical for biological activity^65–70^, receptor binding^70–74^, and folding^73,75^ (**Fig. 2a**).

In the screen, *NMU* knockout animals exhibited the strongest significant median lifespan extension (**Fig. 1d**). We therefore generated an independent larger cohort of male killifish for comparison of wildtype with *NMU* knockout longevity (n = 43 wildtype; n = 43 *NMU* knockout). Consistent with our screen, we found that *NMU* knockout resulted in a significant 21% median lifespan extension in male killifish (*P* = 0.0011 log-rank Mantel–Cox test; **Fig. 2b**; **Supplementary Table 4**). Although some early mortality was observed in this cohort (particularly in wildtype), censoring deaths that occurred before 125 days of age still resulted in a significant 15% lifespan extension with *NMU* knockout (*P* = 0.0024 log-rank Mantel–Cox test; **Extended Data Fig. 2e**), indicating the lifespan extension was not solely driven by early mortality in the wildtype group (see also **Extended Data Fig. 9b** for an additional independent lifespan cohort comparing *NMU* knockout and wildtype).

Furthermore, using the survival data of *NMU* knockouts, we estimated age-specific mortality rates, an approach commonly used across species to characterize demographic aging^76–79^. Because mortality rate estimates can depend on binning choice, we also used a bootstrap sensitivity analysis with variable-width binning. Both types of analyses consistently showed that *NMU* knockouts had a lower mortality rate across ages (**Fig. 2e**, **Extended Data Fig. 2b**).

In the screen, *GAL* knockout animals exhibited significant lifespan extension, whereas *AgRP* knockout animals had the strongest median lifespan shortening (**Fig. 1d**). We therefore also generated an independent larger cohort of male killifish to compare the longevity of wildtype, *GAL* knockout, and *AgRP* knockout killifish (n = 40 wildtype; n = 40 *GAL* knockout; n = 40 *AgRP* knockout). This validation cohort was maintained using automated feeders^80^ (see Methods), which dispensed approximately 50% less food than the manual feeding regimen used in the initial screen, and overall, lifespans were longer in this validation cohort likely due to this reduced food amount. Nonetheless, and consistent with our initial screen, we found that *GAL* knockout resulted in a significant 9% median lifespan extension in male killifish (*P* = 0.0038 log-rank Mantel–Cox test; **Fig. 2c**; **Supplementary Table 4**) and *AgRP* knockout resulted in a significant 20% median lifespan shortening in male killifish (*P* = 0.0003 log-rank Mantel–Cox test; **Fig. 2d**; **Supplementary Table 4**).

Consistently, when we estimated age-specific mortality rates, we found *GAL* knockout had a slightly lower estimated age-specific mortality rate (**Fig. 2f, Extended Data Fig. 2c**), whereas *AgRP* knockout showed a higher estimated age-specific mortality rate than wildtype, especially at young age (**Fig. 2g**, **Extended Data Fig. 2d**).

Together, these independent cohorts validate the longevity phenotypes identified in the screen, demonstrating that loss of individual neuropeptide genes can reproducibly extend or shorten vertebrate lifespan.

### The conserved neuronally-expressed neuropeptide NMU impacts longevity and size in both sexes

We focused on the *NMU* neuropeptide because *NMU* knockouts exhibited a large and reproducible lifespan extension (**Fig. 1**, **Fig. 2b**). In mammals and zebrafish, *NMU* has been shown to regulate energy homeostasis^81–83^ and stress response^84,85^, as well as sleep^86^, and to influence the immune system in peripheral tissues^87–91^. In *C. elegans*, knockout of a Neuromedin U receptor homolog (*nmur-1*) has been found to extend lifespan in a food type-dependent manner^92–94^, although the corresponding neuropeptide (*nlp-44*) is not well conserved with vertebrate NMU and its effects on lifespan have not been examined. Importantly, whether the *NMU* neuropeptide regulates lifespan has never been tested in vertebrate animals.

Using *in situ* hybridization chain reaction (HCR) on killifish brain sections with probes targeting the *NMU* transcript, we examined *NMU* expression in the killifish brain and enteric nervous system, as *NMU* is reported to be expressed in these tissues in mammals^88–90,95–98^. We observed *NMU* expression in a small population of neurons in the periventricular hypothalamus of adult killifish (**Fig. 2h**; 1.5-month-old female), similar to observations in mammals^95–98^. We also observed expression of *NMU* in a population of neurons (marked by the *ELAVL3* neuronal marker) in the intestine of adult killifish (**Extended Data Fig. 3;** 2-month-old female), in line with observations in mammals^88–90^. Thus, within the tissues examined, *NMU* is expressed in a sparse population of neurons in the adult brain and enteric nervous system, consistent with its expression in mammalian species.

We verified that the frame-shift mutation in *NMU* knockouts resulted in a functional knockout in both young and old animals (**Extended Data Fig. 2a**). Reverse transcription followed by quantitative PCR (RT-qPCR) showed a large decrease in *NMU* transcripts in the brains of *NMU* knockouts in both young (2 months) and old (4 months) individuals (*P* < 0.0001; **Fig. 2i**). This result suggests that the *NMU* frameshift mutation leads to transcript degradation (likely by nonsense-mediated mRNA decay) and that *NMU* transcript degradation is maintained throughout lifespan, resulting in essentially a null mutant (**Fig. 2i**). Together with our lifespan experiments (**Fig. 2b**), these studies suggest that reduction of a neuropeptide expressed in discrete neuronal populations can extend lifespan in male killifish.

We next tested the effect of *NMU* knockout on female killifish. We generated an independent cohort of female killifish (n = 21 wildtype; n = 17 *NMU* knockout). Critically, we observed that *NMU* knockout extended lifespan not only in males but also female killifish (37% median lifespan extension; *P* = 0.034 log-rank Mantel–Cox test; **Fig. 2j**). *NMU* knockout females were also found to have a slightly lower estimated age-specific mortality rate (although larger cohorts will be needed to determine robustness of this observation; **Extended Data Fig. 2f**). Together, these data show that *NMU* knockout has a reproducible impact in extending lifespan and that this effect is seen in both sexes.

We also observed that both male and female *NMU* knockout animals were small in stature, consistent with our observations in male killifish in our screen (**Extended Data Fig. 4a**). The size difference between wildtype and *NMU* knockout animals likely occurs during the transition between juveniles and sexual maturity, as wildtype and *NMU* knockout juveniles were the same length (**Extended Data Fig. 4b**). After sexual maturity, both wildtype and *NMU* knockout animals grew at a similar rate (**Extended Data Fig. 4c,d**).

Overall, these results show that reduction in the expression of the *NMU* neuropeptide leads to a robust lifespan extension in both sexes, uncovering a previously unknown role for *NMU* in regulating vertebrate lifespan.

### *NMU* knockout animals are behaviorally youthful

NMU has been implicated in multiple behaviors. NMU overexpression or administration impacts stress-related responses^84,85^ (the fight-or-flight response) and sleep^86^, whereas *NMU* knockout is associated with changes in feeding and locomotor activity and leads to obesity in mice^83^ (although there are contrasting reports in rats^99^). Consistent with a role in energy balance, genetic variants in *NMU* have been associated with obesity in humans^100^. Does *NMU* knockout impact behaviors in killifish, and are these behavioral changes consistent with their lifespan extension?

To address this question in a systematic manner, we continuously monitored naturalistic behavior in wildtype and *NMU* knockout animals from young (51 days old) to old (139 days old), using our tracking platform^101^ (**Fig. 3a**, scheme). Individually-housed animals were recorded continuously at 20 frames per second, and deep learning models were used to track six body points throughout recordings (as described in^101^). Animals were fed seven times a day via automated feeders. With this system, we first evaluated locomotor and physiological features of *NMU* knockout and wildtype animals. *NMU* knockouts did not display overt changes in locomotor activity (time spent active), movement velocity, or sleep behavior (time spent sleeping) compared to wildtype counterparts across age (**Fig. 3b-d** and **Extended Data Fig. 5a-c;** n = 36 wildtype; n = 25 *NMU* knockout) nor changes in circadian timing of these behaviors (**Extended Data Fig. 5d-f;** n = 23 for wildtype and *NMU* knockout).

**Figure 3.**
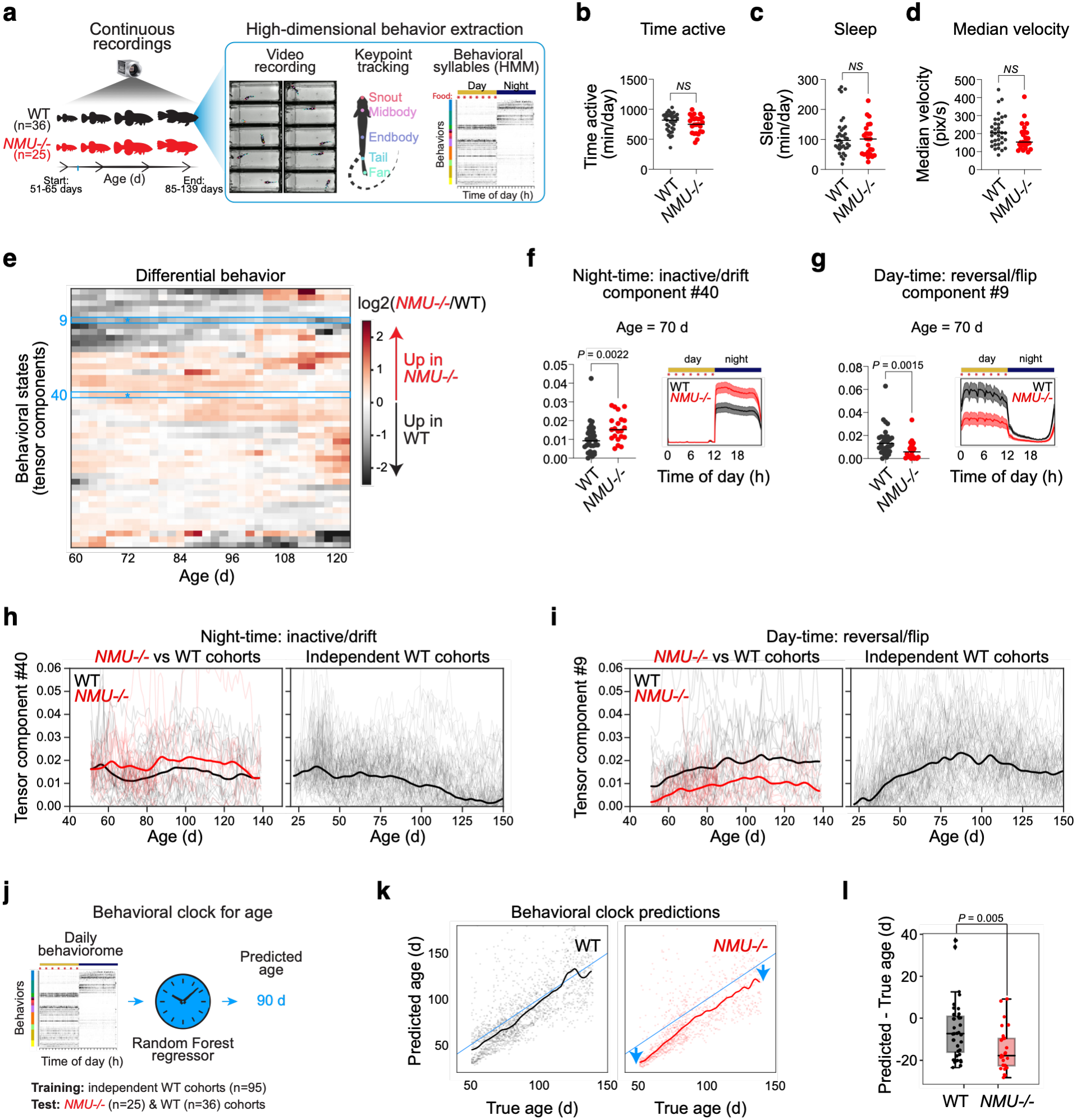
Loss of *NMU* leads to specific naturalistic behavioral changes that collectively predict a youthful state. **a**, Continuous monitoring of naturalistic behavior using a video-tracking platform (see^101^). Male fish were enrolled in rolling cohorts due to space constraints: Cohort 1 (67-139 days old; *NMU* knockout n = 10; WT n = 11), Cohort 2 (51-85 days old; *NMU* knockout n = 15; WT n = 15), Cohort 3 (51-139 days old; WT n = 10). **b,** Mean time (min) spent active at 70 days old. **c**, Mean time (min) spent sleeping (sleep is defined as > 1 min of inactivity) at 70 days old. **d**, Median velocity (pixels traveled per minute) at 70 days old. **b**-**d**, Line indicates mean. Each point is an individual animal. NS, *P* ≥ 0.05 using unpaired nonparametric Mann–Whitney test. **e**, Differential behavior: log_2_ fold change in behavior of *NMU* knockout to wildtype animals. Blue boxes indicate behavioral states (tensor components) that highlighted in **f** and **g.** Example of behavioral states (tensor components) that are significantly different between *NMU* knockout and wildtype animals at 70 d: night-time inactivity/drift behavior (**f**) and day-time reversal/flip behavior (**g**). For each behavior: (left) individual animals weighting. Line indicates mean. Each point represents an individual animal; and (right) mean +/- s.e.m. for age-factor weights by time-of-day factor for the *NMU* knockout (red) vs. wildtype (black) animals. **h**, Night-time inactivity/drift behavior (tensor component #40) in both wildtype and *NMU* knockout animals across age (left). This tensor is elevated in *NMU* knockout animals and declines with age in independent wildtype cohorts (n = 95; right). **i**, Day-time reversal/flip behavior (tensor component #9) for both wildtype and *NMU* knockout animals across age (left). This tensor is lower in *NMU* knockout animals and increases with age in independent wildtype cohorts (n = 95; right). **j,** The behavioral clock for age is a random forest regressor that takes as its input the daily ‘behaviorome’ (high-dimensional behavioral data) of a given animal and predicts the age of the animal on that day (trained on longitudinal behavioral data from independent wildtype cohorts n = 95^101^). **k**, Prediction of animals age for both wildtype and *NMU* knockout animals using the behavioral clock across each day of their life (from 51 to 139 days old). Solid line represents the median. Each point is an individual animal on one day of its life. **l**, The mean difference between wildtype and *NMU* knockout animals predicted age and true age across life. Each point is an individual animal. Statistical significance in all panels was calculated using unpaired nonparametric Mann–Whitney test. (**b-l,** n = 36 WT and n = 25 *NMU* knockout in 3 independent cohorts).

We also observed no significant difference in food consumption, measured by scoring whether animals consumed available food after food delivery (see Methods), between wildtype and *NMU* knockout animals across four different ages (n = 15, 25, 10, and 10 male *NMU* knockout animals; n = 15, 26, 11, and 11 male wildtype animals at 60, 80, 100, and 120 days, respectively; **Extended Data Fig. 5g**). Our analysis of feeding behaviors (see below) also did not reveal striking differences in *NMU* knockout animals, although there was a slight increase in feeding in *NMU* knockout animals at 70 days that was not maintained at later ages (see below, **Extended Data Fig. 5h,i**). Consistent with these findings, despite being shorter in length, *NMU* knockout animals did not differ significantly in body weight from wildtype animals at either 1 or 4 months of age (**Extended Data Fig. 4e,f**). In fact, at old age (4 months), *NMU* knockout animals exhibited elevated body mass index (BMI) and elevated Fulton’s body condition factor (K; a commonly used length-normalized measure of body condition in fish^58^) (**Extended Data Fig. 4f**). Together, these findings suggest that the role of NMU in regulating energy balance may be evolutionarily conserved across vertebrates.

To identify specific behaviors that could be impacted by *NMU* knockout in an unbiased fashion, we extracted ‘behavioral syllables’—short behavioral motifs^102,103^—using a Gaussian hidden Markov model and used tensor component analysis^104^ to analyze behavioral syllable dynamics across age in wildtype and *NMU* knockout (**Extended Data Fig. 6**), as described^101^. We quantified differential behavior use across ages and observed clear behavioral differences between *NMU* knockout and wildtype animals (**Fig. 3e**). Notably, *NMU* knockout animals exhibited significantly increased inactive/drift state (one of the tensor components) during the night compared to wildtype animals (**Fig. 3f**; **Fig. 3h**). Interestingly, this tensor component was found to decrease with age (**Fig. 3h**), thus its elevated usage in *NMU* knockouts may reflect a more youthful behavior. In contrast, *NMU* knockout animals exhibited significantly reduced reversal/flip state (another tensor component) during the day compared to wildtype animals (**Fig. 3g**; **Fig. 3i**); this tensor component instead was found to increase with age (**Fig. 3i**) and thus its reduced usage in *NMU* knockouts also reflects a more youthful behavior.

More generally, among the tensor components most strongly correlated with age, including both components that increased and decreased with age, *NMU* knockout animals generally showed trajectories consistent with a more youthful state relative to wildtype (**Extended Data Fig. 7**). One exception was component #18 (daytime inactivity), for which *NMU* knockout animals instead showed a more age-like phenotype (**Extended Data Fig. 7a**). Such reduced daytime activity has also been reported in adult *NMU* knockout zebrafish^86^. Not all behaviors differed consistently between *NMU* knockout and wildtype animals across age. For example, feeding behavior was modestly increased in *NMU* knockout animals at 70 days of age, but this difference was not maintained throughout ages (**Extended Data Fig. 5h,i**), consistent with the absence of overt differences in overall food consumption (**Extended Data Fig. 5g**). These data reveal that *NMU* knockout results in several behavioral shifts that are linked to youth, including behaviors that relate to activity and sleep/circadian rhythm (in line with findings in other vertebrates^86,105^).

To explore if *NMU* knockout animals exhibit overall different behavioral states and test how this may relate to age, we leveraged our ‘behavioral clock’—a machine learning model that predicts the age of an animal based on its ensemble of behavioral syllables each day throughout life^101^ (**Fig. 3j**). As a control, our behavioral clock (built on independent wildtype cohorts from Bedbrook *et al.*^101^) accurately predicted wildtype animal age within 6 days (**Fig. 3k**). Interestingly, we found that *NMU* knockout animals were predicted to be significantly behaviorally younger (median −17 days) across the range of ages recorded (51−139 days) compared with the matched wildtype controls (**Fig. 3k,l**; *P* = 0.005, Mann–Whitney test). These data suggest that *NMU* knockout animals are behaviorally more youthful overall, consistent with their extended lifespan, and that *NMU* knockout does not extend the unhealthy portion of life.

Taken together, these data indicate that knockout of *NMU* in killifish does not result in large differences in overall locomotor activity, sleep behavior, or overall food consumption but leads to changes in specific behaviors associated with youthfulness, including increased inactive/drift behavior at night. These quantitative analyses also suggest that *NMU* knockouts are not only long-lived but also preserve youthful properties over a longer period of time.

### Expression pattern and role of NMU receptors in longevity

Neuropeptides function by binding to their cognate receptors, allowing cell-to-cell and even organ-to-organ communication^19–30^. NMU has two main receptors that are conserved in fish and mammals: NMUR1 (NMUR1a and NMUR1b in killifish) and NMUR2. We used whole-tissue clearing and HCR with probes specific to the *NMUR1a* transcript to globally assess *NMUR1a* expression throughout the brain and pituitary. In the 1-month-old female brain, surprisingly we found that *NMUR1a* was highly expressed in the pituitary (**Fig. 4a** and **Extended Data Fig. 8a**), which has not been widely reported in mammals although the NMU peptide has been shown to be abundant in the anterior pituitary in mammals^95,106^ and can bind an NMUR1 ortholog expressed in the anterior pituitary (growth hormone secretagogue receptor)^107^. In the killifish pituitary, *NMUR1a* was expressed in cells that also express growth hormone (*GH*) but not in cells that express pro-opiomelanocortin (*POMC*) (**Fig. 4b**). These observations are intriguing in light of our findings that *NMU* knockouts are small and long-lived, similar to *GH*-deficient mutants in mammals^6,9,108^. *NMUR2* was expressed in neurons in the hypothalamus (**Extended Data Fig. 8b**), in line with observations in other vertebrates, including mammals^84,86,98^, and *NMUR1b* was not detected in the killifish brain (**Extended Data Fig. 8a**), consistent with observations in zebrafish^86^. Because one *NMU* receptor has been reported to be expressed in type 2 innate lymphoid cells in the intestine in mammals^87–91^, we examined intestinal expression of the *NMU* receptors by HCR. We found that *NMUR2* was expressed in a sparse population of nonneuronal and nonendocrine cells in the microvilli of the killifish intestine (**Extended Data Fig. 8c**), which could be immune cells. Thus, within the tissues examined, the expression of *NMU* receptors is largely conserved across killifish and mammals and spans a variety of different organs and systems (nervous, endocrine, and enteric).

**Figure 4.**
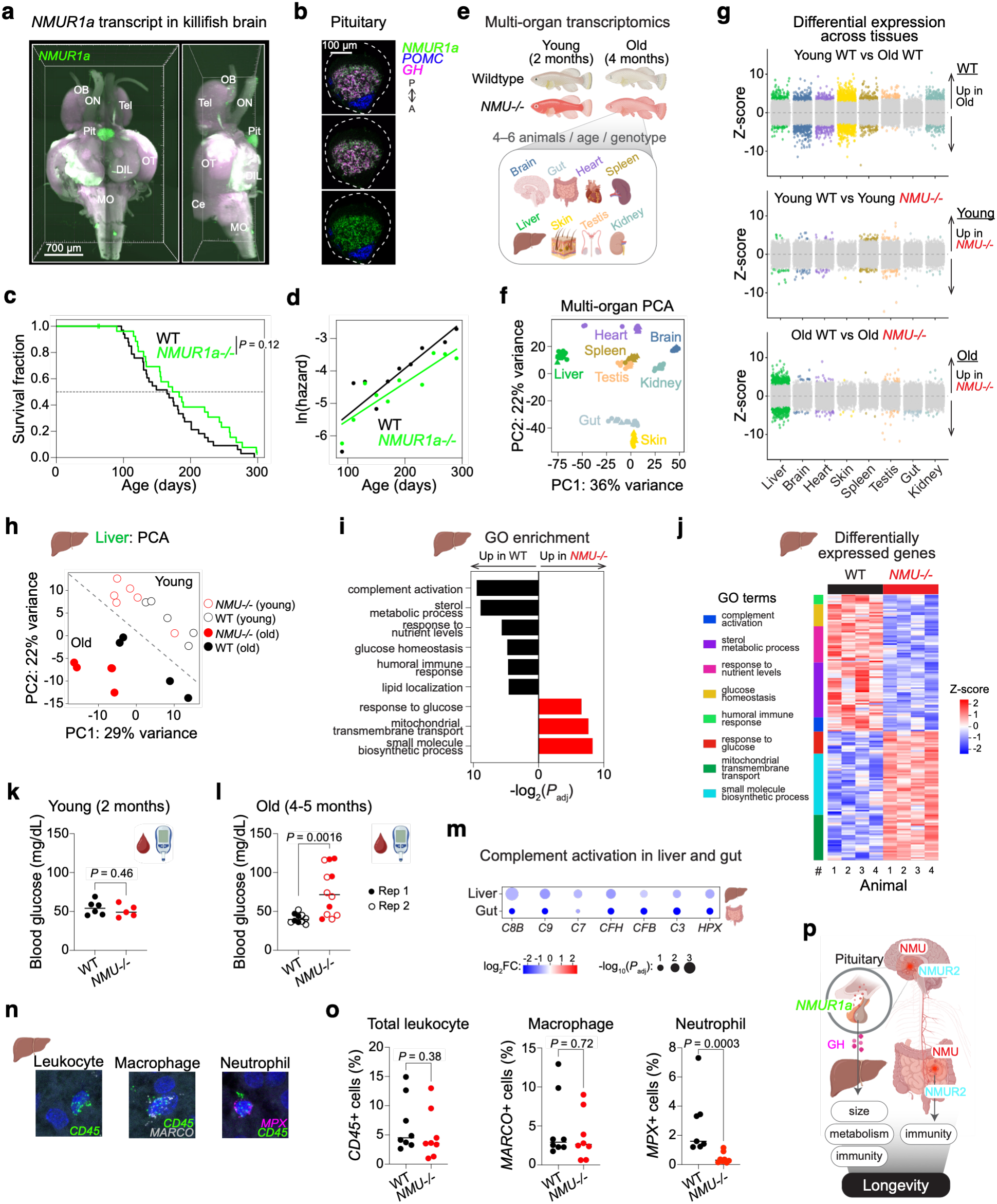
*NMU* knockout impacts the systemic state of the animal, affecting metabolism and immune pathways. **a**, *NMUR1a* by *in situ* hybridization (HCR) of cleared killifish brain of an adult (1-month old) wildtype female showing the *NMUR1a* transcript (green) expressed in the pituitary (Pit) ventral to the brain. Scale bar = 700 μm. **b**, *In situ* hybridization (HCR) of a section of the pituitary of an adult (1-month-old) wildtype female labeling *NMUR1a* (green) and pituitary cell-type markers *POMC* (Blue) and *Growth Hormone* (*GH*, pink). Merged image of all three cell-type makers (top). Image of HCR transcript labeling of *GH* and *NMUR1a* (middle). Image of HCR transcript labeling of *POMC* and *NMUR1a* (bottom). Scale bar = 100 μm. **c**, Impact of *NMUR1a* knockout on lifespan (**Supplementary Table 12**) of male animals (n = 33 wildtype; n = 28 *NMUR1a* knockout). *NMUR1a* knockout results in a modest 5% median lifespan extension (*P* = 0.12 log-rank Mantel–Cox test). Vertical markers indicate censored animals. **d**, Natural logarithm of the estimated hazard as a function of age comparing wildtype and *NMUR1a* knockout calculated in 20-day age bins. Solid lines indicate linear least-squares regression fits for each genotype. **e**, Experimental paradigm for multiorgan RNA-sequencing performed on 8 different organs in young and old of both wildtype and *NMU* knockout animals. **f**, Principal component analysis (PCA) after variance stabilizing transformation of counts shows that organs separate in principal component (PC) space. **g**, (top) Colored dots represent genes in which there was a statistically significant difference in expression across 8-organs in wildtype animals (**Supplementary Table 6**). (middle) Colored dots represent genes in which there was a statistically significant difference in expression between young wildtype and *NMU* knockout animals across 8 organs (**Supplementary Table 7**). (bottom) Colored dots represent genes in which there was a statistically significant (FDR adjusted P ≤ 0.05) difference in expression between old wildtype and *NMU* knockout animals across 8 organs (**Supplementary Table 8**). **h**, PCA after variance stabilizing transformation of counts comparing *NMU* knockout animals (red) with wildtype (black) at both young (open circle) and old (filled circle) timepoints. PCA plots for all organs are shown in **Extended Data Fig. 12**. **i**, GO-term pathway enrichment analysis of significantly differentially expressed genes between the livers of old wildtype and *NMU* knockout animals (FDR adjusted *P* < 0.05) (**Supplementary Table 9**). **j**, Heatmap of individual genes (columns) composing GO-terms (top). Each row represents an individual wildtype (n = 4) and *NMU* knockout (n = 4) animal. **k**, Blood glucose was measured after a 24-h fast in young (2-month-old) male wildtype (n = 6) and *NMU* knockout animals (n = 5). **l**, Blood glucose was measured after a 24-h fast in old (4 to 5-month-old) male wildtype (n = 10) and *NMU* knockout animals (n = 11). Animals were from two experimental replicates (replicate 1 represented by solid dots and replicate 2 represented by open dots). **k-l**, Line indicates mean. Each point is an individual animal. *P*-values were determined using the unpaired nonparametric Mann–Whitney test. **m**, Log_2_ fold change in expression and FDR adjusted *P*-value (Padj) for genes related to complement activation GO term for both the liver and intestine. **n**, Example RNA *in situ* hybridization (multiplexed HCR) images of male liver sections staining for (left) leukocytes *CD45* (green), (middle) macrophage co-stained for *CD45* (green) and *MARCO* (white); (right) neutrophil co-stained for *CD45* (green) and *MPX* (magenta), and DAPI (blue). **o**, Proportion of different immune cells in livers from old (4-month-old) *NMU* knockout and wildtype animals (n = 8 animals per genotype for CD45/MARCO; n = 7 wildtype and n = 8 *NMU* knockout animals for MPX). Line indicates median. Each point is an individual animal. *P*-values were determined using the unpaired nonparametric Mann–Whitney test. **p**, Model for NMU’s role in organismal phenotypes.

To investigate whether NMU receptors could mediate the lifespan effect of NMU, we generated both *NMUR1a* and *NMUR2* mutant animals using CRISPR/Cas9 with guide RNAs targeting the second exons of each gene and selected frameshift mutations (**Extended Data Fig. 9a**). Homozygous *NMUR1a* and *NMUR2* knockout lines were established, and the targeted mutations were confirmed by PCR amplification and sequencing of the edited loci (**Extended Data Fig. 9a**). To evaluate the effects of these knockouts on lifespan, we generated a cohort of homozygous *NMUR1a* knockout, *NMUR2* knockout, and *NMU* knockout animals as well as a matched wildtype control group (n = 71 *NMUR1a* knockout, n = 58 *NMUR2* knockout, n = 48 *NMU* knockout, and n = 71 wildtype). As in previous experiments, *NMU* knockout animals exhibited significant lifespan extension (15% median lifespan extension*; P* = 0.022, log-rank Mantel–Cox test; **Extended Data Fig. 9b,e**; **Supplementary Table 12**). *NMUR1a* knockout animals showed a non-significant trend toward lifespan extension (8% median lifespan extension; *P* = 0.195, log-rank Mantel–Cox test; **Extended Data Fig. 9c,f**; **Supplementary Table 12**). *NMUR2* knockout did not significantly affect lifespan (*P* = 0.326, log-rank Mantel–Cox test, **Extended Data Fig. 9d,g**; **Supplementary Table 12**). In an independent replicate cohort comparing *NMUR1a* knockout with wildtype (n = 28 *NMUR1a* knockout, n = 33 wildtype), we again observed a modest, non-significant extension in median lifespan (5% median lifespan extension*; P* = 0.12, log-rank Mantel–Cox test; **Fig. 4c**), and a lower mortality rate across ages with *NMUR1a* knockout (**Fig. 4d**). Together, these findings suggest that *NMUR1a* knockout (but not *NMUR2* knockout) may partially phenocopy the lifespan extension of the *NMU* knockout.

In addition to longevity, we tested animal size at sexual maturity. *NMUR1a* knockout animals completely phenocopied the small size of *NMU* knockout animals at sexual maturity (*NMU* knockout, *P* = 0.038; *NMUR1a* knockout, *P* < 0.0001, Kruskal-Wallis test) (**Extended Data Fig. 9h**). *NMUR2* knockout animals showed no significant difference in body length (**Extended Data Fig. 9h**). In an independent cohort of animals, we also measured body length and weight at an old age (4-5 months) and found that, consistent with the results at sexual maturity, both *NMU* and *NMUR1a* knockout animals were smaller, whereas *NMUR2* knockout showed no significant difference in body length (**Extended Data Fig. 9i**). Both *NMU* and *NMUR1a* knockout also exhibited significantly elevated BMI and Fulton’s index at an old age, whereas *NMUR2* knockout animals showed no significant difference in these measures (**Extended Data Fig. 9k,l**). Thus, *NMU* knockout animals are small and significantly long-lived, whereas *NMUR1a* knockout animals are small and exhibit a more modest lifespan extension (**Extended Data Fig. 9m,n**), indicating that animal size and longevity phenotypes can be partially uncoupled. Additionally, there was no correlation between longevity and size at sexual maturity among *NMU* knockout individuals (**Extended Data Fig. 9o**). Together, these data suggest that NMU signaling through NMUR1a may contribute to its effect on size, and partially lifespan, and that additional receptors or pathways may also mediate the full effects of NMU on lifespan.

### Systemic actions of NMU neuropeptide

The localization of NMU receptors in the pituitary and in the periphery suggests that this neuropeptide could have systemic effects. We therefore asked whether the NMU neuropeptide could relay systemic information to multiple peripheral organs. To comprehensively characterize the impact of *NMU* deficiency across diverse organs, we performed transcriptomic profiling of 8 organs (brain, heart, intestine, kidney, liver, skin, spleen, and testis) from wildtype and *NMU* knockouts at both young (2 months) and old (4 months) ages (**Fig. 4e** and **Extended Data Fig. 10**). Animals were fasted for 24 hours prior to sacrifice. As expected, principal component analysis (PCA) of the transcriptomes clearly separated samples by tissues (**Fig. 4f**). PCA also separated samples by age in most organs, and by genotype (*NMU* knockout vs. WT) in the liver (**Fig. 4h**; **Extended Data Fig. 12-13**). In the liver and in other organs, *NMU* knockout transcriptomes did not exhibit a broad shift toward the transcriptional state of younger wildtype animals by PCA (**Fig. 4h; Extended Data Fig. 12**).

We therefore investigated the impact of *NMU* knockout on specific genes in different organs as a function of age by performing differential expression analysis between *NMU* knockout and wildtype for each organ. As expected, across organs, there were many significantly differentially-expressed genes with age, regardless of genotype (**Fig. 4g** and **Extended Data Fig. 11a**). Young *NMU* knockout animals exhibited moderate gene expression differences compared to wildtype counterparts in the liver, brain, spleen, and testis, with low levels of differential expression for the remaining 4 organs (**Fig. 4g**, middle; **Extended Data Fig. 11b**). By contrast, old *NMU* knockout animals showed striking changes in the liver (733 significantly differentially expressed genes), followed by the intestine (48 significantly differentially expressed genes), with more modest changes in other organs (**Fig. 4g**, bottom; **Extended Data Fig. 11b**). Some of these changes were also observed in young *NMU* knockouts, albeit to a lesser degree (**Extended Data Fig. 14**). We did not detect expression of *NMU* or its receptors in the liver itself (**Extended Data Fig. 8d-g**). Thus, the large transcriptomic changes in the liver are unlikely to be a direct consequence of NMU action on the liver, and could instead reflect the indirect effects of NMU on the liver via the pituitary gland where *NMUR1a* is expressed. The pituitary gland is known to regulate liver physiology through endocrine signaling, including GH, thereby affecting growth, metabolism, and immune regulation^9,63,64,108^. Consistent with a change in endocrine signaling, Ingenuity Pathway Analysis (IPA) upstream regulator analysis predicted a decrease in GH signaling in the liver of *NMU* knockout animals (**Extended Data Fig. 15a**). While we could not readily measure GH levels in the killifish, we assessed signaling pathways linked to growth in the liver: AMPK signaling, which restrains anabolic growth^109^, and mTOR signaling, which promotes protein synthesis and growth^110^. Western blot analysis showed that *NMU* knockout animals exhibited increased phosphorylated AMPK (compared to total AMPK) and decreased phosphorylated S6, a downstream substrate of the mTOR pathway^58,110^ (compared to total S6) in liver samples from 1-month-old male animals (n = 6 wildtype; n = 6 *NMU* knockout; p-AMPK/AMPKα, *P* = 0.0411 Mann–Whitney test; p-S6/S6, *P* = 0.0152 Mann–Whitney test; **Extended Data Fig. 15b-d**). The increased AMPK signaling and reduced mTOR signaling in the liver of *NMU* knockout animals are both consistent with a state of reduced GH signaling and somatic growth, and both signaling states have been associated with increased longevity across species^58,111,112^.

To investigate more broadly which biological pathways were impacted by *NMU* knockout in different organs, we performed gene set enrichment analysis (GSEA) in old age, which revealed significant GO pathways (FDR-adjusted *P* < 0.1) in four of the eight organs (**Extended Data Fig. 15e**). Interestingly, GSEA revealed that *NMU* knockout animals exhibited significant changes in metabolic pathways in the spleen, liver, and gut. Pathway enrichment analysis focusing on the liver transcriptome also confirmed a shift in GO terms related to metabolism, including dampening of nutrient-responsive pathways and sterol/cholesterol biosynthesis, alongside a striking shift in pathways related to glucose metabolism (**Fig. 4i**). Specifically, *NMU* knockout animals exhibited an increase in pathways involved in responsiveness to glucose and other carbohydrates and a drop in pathways involved in glucose homeostasis (**Fig. 4i,j**; **Extended Data Fig. 16a**). Together, these observations suggest systemic changes to metabolism with *NMU* knockout.

The liver serves as a vital metabolic organ, and one of its major roles is to regulate uptake and release of blood glucose^113,114^. Thus, to functionally validate these transcriptomic observations, we measured 24-h fasting blood glucose levels in *NMU* knockout and wildtype animals at both young and old time points (**Fig. 4k,l**). While there was no statistically significant difference in blood glucose between young *NMU* knockout and wildtype animals (**Fig. 4k**; *P* = 0.46 Mann–Whitney test), old *NMU* knockout animals exhibited significant elevations in fasting blood glucose levels compared with age-matched wildtype animals (**Fig. 4l**; *P* = 0.0016 Mann–Whitney test). These data indicate that knockout of *NMU* results in elevated systemic blood glucose levels in old age under fasting conditions, consistent with the large transcriptomic shifts in glucose metabolism pathways we observed in the *NMU* knockout liver and with findings in mouse *NMU* knockouts^83^.

Interestingly, we also observed a dampening of immune pathways in both the liver and the intestine of *NMU* knockouts, including complement and innate immune response pathways (**Fig. 4i,m**; **Extended Data Fig. 16b**). In the liver, pathway enrichment analysis revealed a large and significant decrease in terms relating to complement activation and the humoral immune response in *NMU* knockout animals compared to wildtype (FDR-adjusted *P* < 0.05) (**Fig. 4i,m**; **Extended Data Fig. 16b**). Several complement genes that were downregulated in *NMU* knockout compared to wildtype animals (including *C9*, *C8B*, *C3*, and *COLEC10*) were significantly upregulated with age in a published killifish liver transcriptomic dataset spanning 6 different ages^115^ (**Extended Data Fig. 16b-c**). Thus, the reduced complement and innate immune signaling observed in *NMU* knockout animals is consistent with a more youthful hepatic immune transcriptional profile. Similarly, in the intestine, pathway enrichment analysis revealed a large and significant decrease in terms relating to complement activation and the innate immune response in *NMU* knockout animals compared to wildtype (**Fig. 4m**; **Extended Data Fig. 17a,b**). Together, these shared expression changes across organs reveal a systemic shift toward a different immune state in *NMU* knockouts that could also contribute to longevity.

Given the reduction in innate immune response pathways in *NMU* knockout livers, we next asked whether these changes in immune-related gene expression were accompanied by alterations in hepatic immune cell composition, focusing on innate immune cells. We performed multiplexed HCR staining for total leukocytes (*CD45*-positive), as well as two innate immune cell types—macrophages (*MARCO*-positive) and neutrophils (*MPX*-positive)—in livers from old (4 months) *NMU* knockout and wildtype animals (n=8 animals per genotype for CD45/MARCO staining; n=7 wildtype and n=8 *NMU* knockout animals for CD45/MPX staining). Animals were fasted for 24 hours prior to sacrifice and perfused to focus the analysis on tissue-resident and infiltrating immune cells. *NMU* knockout animals did not exhibit changes in the overall abundance of *CD45*-positive total leukocytes and *MARCO*-positive macrophages but showed significantly fewer hepatic *MPX*-positive neutrophils (**Fig. 4n,o**; **Supplementary Table 11**). We did not detect *NMU* or *NMU* receptor expression in hepatic neutrophils by multiplexed HCR (**Extended Data Fig. 8d–g**), suggesting that the reduction in hepatic neutrophils is unlikely to arise from the direct action of NMU on these cells. Together, these findings support the transcriptomic evidence of reduced innate immune signaling in *NMU* knockout livers.

Thus, *NMU* loss triggers changes in multiple organs and systems, largely related to glucose metabolism and immune pathways, both potentially relevant to the systemic effects of *NMU* on lifespan extension (**Fig. 4p**).

## Discussion

Fundamental insights into biology have emerged from functional genetic screens of organismal biology, from development^116–120^ to behavior^118,121–125^. While key understanding of the genetics of longevity resulted from studying relatively short-lived invertebrates (for example, high-throughput RNAi screens in *C. elegans* identified conserved pathways critical to longevity^126–131^), functional genetic screens of vertebrate longevity had not been feasible because of the much longer lifespans of typical vertebrate model organisms.

A high-throughput approach to probe vertebrate longevity could reveal novel vertebrate specific longevity pathways as well as new ways to modulate known conserved longevity pathways. Here, we leveraged a genetically-tractable and naturally short-lived vertebrate, the African killifish, to perform the first large-scale functional genetic screen for longevity in a vertebrate. We targeted neuropeptides because these peptides are known to modulate behavior and exert potent influences on animal physiology critical to health^19–30^. Using CRISPR/Cas9 genome engineering methods, we screened a mutant library of 22 human-conserved neuropeptide-encoding genes for lifespan, and discovered six neuropeptide-encoding genes that, when knocked out, either shortened (*AgRP*, *CORT*, *TAC1*) or extended (*NMU, GAL, HCRT*) vertebrate lifespan. These neuropeptides are known to be linked to key aspects of physiological homeostasis, including feeding, sleep, growth, and stress; the lifespan modulation exerted by each neuropeptide likely relates to these unique and complex interactions with animal physiology. Our findings suggest that neuropeptides represent a promising class of vertebrate longevity factors, concordant with the known importance of peptides in regulating organismal health and physiology^19–30^, as well as the key role of the hypothalamus in metabolism^19,132–134^ and aging^9,11–14,40,135–137^. Given the critical impact of several neuropeptide mutants on vertebrate lifespan, it will also be informative to screen additional single-copy neuropeptide mutants and double mutants of neuropeptide genes duplicated in the killifish genome for longevity phenotypes.

Loss of *NMU* produced a statistically significant extension of lifespan. *NMU* is conserved among killifish, rodents, and humans, whereas its homologous peptides in *C. elegans* and *Drosophila* are less well conserved. In *C. elegans*, knockout of the *NMU* receptor ortholog (*nmur-1)* extends lifespan in a diet-dependent manner^92,93,138^. Although *NMU* receptor knockouts in killifish are not associated with strong lifespan extension, together these observations suggest some conservation of the NMU signaling pathway in lifespan regulation and may point to potential gene-environment interactions in its regulation of longevity. Additionally, using our first-in-kind vertebrate behavioral monitoring platform^101^ to gain a quantitative behavioral perspective on the aging process, we discovered that *NMU* knockout animals are not only long-lived but also exhibit a more youthful behavioral profile over much of the lifespan, suggesting that *NMU* knockout also extends healthspan.

Our results support a model in which NMU influences systemic physiology, including growth and metabolism, through endocrine signaling. The NMU receptor *NMUR1a* is coexpressed with *GH* in the pituitary, and loss of either *NMU* or *NMUR1a—*but not *NMUR2—*results in reduced body size. This is intriguing in light of findings that reduced GH signaling leads to lifespan extension in mice^6,9,108,139,140^. However, given that *NMUR1a* knockout produces only a modest lifespan extension compared with *NMU* knockout, reduced growth alone is unlikely to explain the full longevity phenotype of *NMU* knockout, and other factors, including changes in the immune system, may also be involved. It will be important to investigate potential crosstalk between metabolism and the immune system in *NMU* knockout longevity. Interestingly, *NMU* knockout resulted in transcriptional remodeling of the liver, with a decrease in GH signaling signature. As we did not detect *NMU* or its receptors in the liver, this remodeling may arise indirectly through endocrine regulation from pituitary signals, aligned with recent evidence from *Drosophila* that neuropeptides can regulate aging and peripheral physiology through multi-organ endocrine circuits^33^. Nevertheless, we cannot exclude additional mechanisms, including neural regulation of liver function or signaling through an alternative, unidentified *NMU* receptor^107^. Future development of temporally and tissue- or cell-type restricted genetic perturbation approaches in killifish will be important for determining whether adult-onset loss of *NMU* extends lifespan independently of its developmental effects on growth and for defining the precise mechanism through which NMU regulates longevity.

*NMU* knockout animals developed elevated fasting blood glucose with age, a phenotype also reported in *NMU* knockout mice^83^. In other vertebrate models (mouse, zebrafish), *NMU* has been proposed to have anorectic effects that limit food intake and weight gain, as well as glucose normalizing effects^83,141,142^. Consistent with a role for NMU in energy balance, *NMU* gene variants are associated with obesity in humans^100^. Impaired glucose regulation has also been reported in adults with untreated congenital growth hormone deficiency^143,144^. The emergence of elevated fasting glucose in a long-lived animal is perhaps paradoxical, because hyperglycemia is normally associated with adverse health outcomes in humans^145^ and is not generally expected to promote longevity^146–149^. Although our data do not distinguish whether this age-dependent elevation is detrimental but tolerated, compensatory, or part of a longevity-supporting physiological state, its coexistence with extended lifespan demonstrates that elevated fasting blood glucose does not preclude longevity in this context. Longitudinal assessment of glucose tolerance, insulin sensitivity, and hepatic glucose production, together with analysis of perturbations of glucose metabolism pathways, will be needed to define the relationship between altered glucose regulation and longevity in *NMU* knockouts.

We also found that knockout of *NMU* broadly altered immune homeostasis, including decreased expression of components of complement and innate immune pathways in both the liver and intestine and reducing hepatic neutrophil abundance. Because complement signaling can promote neutrophil recruitment and activation^150,151^, these changes may be linked, although this remains to be tested. These findings are also consistent with the role of NMU as a proinflammatory signal in the intestine and lungs of mice, where NMU can promote inflammation via direct interaction with ILC2 immune cells^87–91^. Because complement and innate immune activity increase with age in killifish, their attenuation in *NMU* knockout animals may represent reduced age-associated inflammatory activation. It is interesting to note that the long-lived insulin receptor mutant in *C. elegans* exhibits decreased expression of immune genes but remains capable of responding to immune challenges when presented with pathogens^152^. An important next step will be to determine how the baseline immune alterations of *NMU* knockouts are still compatible with host defense, for example by testing the susceptibility of *NMU* knockout animals to immune challenges, including pathogens or inflammatory stimuli such as lipopolysaccharides, or whether these changes represent a tradeoff associated with increased lifespan. Thus, multiple aspects of growth, metabolism, and immune regulation may individually or collectively contribute to the observed lifespan extension of *NMU* knockout animals.

Together, these findings reveal neuropeptide signaling as an accessible and tunable node within aging pathways that could serve as a novel target for extending healthy lifespan. Identifying diverse neuropeptides and specific receptors that impact lifespan opens the door to design of a new class of therapeutic strategies for countering age-associated dysfunction and disease.

## Data Availability

All the RNA-seq data generated in this study will be deposited to NCBI-GEO and will be publicly available upon publication.

## Code Availability

All original code will be made available in a public GitHub repository upon publication.

## Acknowledgments

We thank Drs. Blake Laham, Giulia Notarangelo, and Jingxun Chen, as well as Angela Pogson and all members of the Brunet lab and Deisseroth lab, for input on the project and feedback on the manuscript. We thank Dr. Eric Sun for code checking. We thank Natalie Schmahl, S.V. Perry, Jacob Chung, Sarah Boyle, Carolyn Kounellas, and Megan Shanley for excellent killifish husbandry support. We thank Emily Nguyen and Josh Moon for assistance with neuropeptide strain maintenance. We especially thank Dr. Rahul Nagvekar for generous help with genotyping and killifish husbandry. We thank Dr. Jingxun Chen for helpful advice on liver sectioning and HCR for immune cell staining and quantification, Dr. Andrew McKay for providing automated feeders pre-publication, and Dr. Emma Costa for training and support with killifish dissections. This work was supported by R01AG063418 (A.B. and K.D.), R01 AG097491 (A.B. and K.D.), the Milky Way Foundation (A.B.), the Simons Foundation (A.B.), Chan Zuckerberg Biohub–San Francisco (A.B.), a NOMIS Distinguished Scientist and Scholar Award (A.B.), T32 AG047126 (R.D.N.), the Iqbal Farrukh & Asad Jamal Center for Cognitive Health in Aging (R.D.N.), a Brain Resilience Scholar Award from the Knight Initiative for Brain Resilience at the Wu Tsai Neurosciences Institute (R.D.N.), K99AG07687901 (R.D.N.), the Wu Tsai Neurosciences Institute Interdisciplinary Scholar Award (C.N.B.), the Helen Hay Whitney Postdoctoral Fellowship (C.N.B.), T32 AG00266 10 (C.N.B.), K99AG07849901 (C.N.B.), the EMBO Postdoctoral fellowships ALTF 1045-2022 (D.H.) and ALTF 867-2021 (F.B.), and the SNSF Postdoc. Mobility Grant 230454 (D.H), and a Damon Runyon Postdoctoral Fellowship 2461-22 (F.B.).

## Author contributions

R.D.N., C.N.B., K.D., and A.B. designed the project. C.N.B. and R.D.N. performed all experiments with technical support from R.B., notably for lifespan experiments; D.H. performed western blots and helped with blood assays; F.B. helped with the multiorgan RNA-sequencing experiment. R.D.N. and C.N.B. performed analysis with input from all authors. R.D.N. and C.N.B. wrote the manuscript with input from K.D. and A.B., and all authors commented on the manuscript.

## Methods

### African turquoise killifish care and husbandry

African turquoise killifish (GRZ strain), males and females, were maintained according to established guidelines^62,153–156^. Briefly, animals were housed at 26–27°C in a central filtration recirculating system (Aquaneering, San Diego) at a conductivity of 1200–4000 μS/cm and a pH of 6.5–7.5, with a daily exchange of 10% water treated by reverse osmosis (i.e. RO water). Animals were kept on a 12-h light/dark cycle and were fed twice a day on weekdays and once a day on weekends, unless otherwise noted. Adult fish (>1 month of age) were fed dry fish food (Otohime fish diet, Reed Mariculture, Otohime C1), and young fish (<1 month of age) were fed freshly hatched brine shrimp (Brine Shrimp Direct, BSEP6LB). Killifish embryos were raised in Ringer’s solution (Millipore, 96724), with two tablets per liter of RO water and 0.01% methylene blue (i.e. embryo solution) at 26–28°C in 60 mm x 15 mm petri dishes (Fisher Scientific, 07-000-328) at a density of <100 embryos per plate. After 2 weeks in embryo solution, embryos were transferred to moist autoclaved coconut fiber (Eco Earth Coconut Fiber, EE-8) in petri dishes, where they were incubated for another 2 weeks at 26–27°C. After 2–4 weeks on moist coconut fiber, embryos were hatched (4–6 weeks after collection). For hatching, embryos were placed in humic acid solution (1 g/L, Sigma-Aldrich, 53680 in RO water) and incubated overnight at room temperature. All animals were raised in accordance with protocols approved by the Stanford Administrative Panel on Laboratory Animal Care (protocol #APLAC-13645).

### Selection of 22 neuropeptides

We focused on neuropeptide gene families that are well characterized in the literature^19–30,61^ and considered “classical neuropeptides” (76 total neuropeptides enumerated by Burbach^61^). We selected neuropeptide-encoding genes that are known to be expressed in neurons in mammals and are conserved between killifish and humans (64 neuropeptides). To test conservation, we used neuropeptide protein sequences from zebrafish and humans and NCBI BLASTp against *Nothobranchius furzeri* (taxid: 105023) to identify neuropeptide-encoding genes in killifish. Using this homology-based protein identification, we found that 84% of these neuropeptide-encoding genes had identifiable homologs in *N. furzeri* (i.e., 12 were not found or remained unresolved in the killifish genome). Of these 64 neuropeptide-encoding genes, we selected 22 neuropeptides that were single-copy genes and not retained as duplicates following the teleost fish genome duplication (**Supplementary Table 1)**. Importantly, we note that 5 of these 22 neuropeptide-encoding genes were subsequently found to be duplicated, which became clear only with recent improvements to the killifish reference genome and annotation; this is indicated in **Supplementary Table 1**. Of the remaining 42 conserved neuropeptide-encoding genes in *N. furzeri*, 25 are also high-confidence single-copy genes and 17 duplicated (or exhibit a more complex homology structure) in the killifish genome. These remaining neuropeptide genes are interesting candidates for future vertebrate lifespan screens. Thus, the neuropeptide library in our study represents approximately one-third of the conserved classical neuropeptides and encompasses neuropeptides involved in diverse behaviors and physiological states, including feeding, sleep, pain, and aggression^19–30,61^.

### CRISPR/Cas9-mediated knockout screen

For each selected neuropeptide gene, gRNA target sites were identified using CHOPCHOP^157^ (https://chopchop.rc.fas.harvard.edu/) with the Nfu_20140520/Jena genome. Neuropeptide-encoding genes generate prepropeptides that through cleavage and posttranslational modifications in turn produce bioactive peptides. One guide sequence was selected for each target gene of interest. Unless otherwise noted (**Supplementary Table 1**), guides were selected within the gene such that they were after the start codon, within the signal peptide, or within the first functional neuropeptide of the gene. Guide sequences were selected only if followed by the PAM site (5’-NGG-3’) for *Streptococcus pyogenes* Cas9. Guide RNAs were designed for compatibility with Integrated DNA Technologies’ (IDT, Coralville, IA) Alt-R method. All Alt-R CRISPR RNAs (crRNAs) and universal trans-activating crRNA (tracrRNA) were chemically synthesized (2 nmol, IDT). Synthetic Alt-R crRNA and tracrRNA were resuspended in nuclease-free duplex buffer (IDT) to a final concentration of 100 μM each and stored at −20°C. The guide sequences of all crRNAs used in this study are provided in **Supplementary Table 1**.

Briefly, to prepare the gRNA complex, we mixed 1 μL 100 μM tracrRNA, 1 μL 100 μM crRNA, and 31.3 μL nuclease-free duplex buffer (IDT, 11-01-03-01) and annealed them by incubation at 95°C for 5 min. To form the ribonucleoprotein (RNP) complex, the following were mixed: 10 μL gRNA complex, 0.5 μL of a 10 μg/μL rCas9 protein solution (IDT, 1081059), and 5.5 μL 1x phosphate-buffered saline (1x PBS; Corning, 21–040-CV). This mixture was then incubated at 37°C for 10 min. To prepare the injection mixture, the following were mixed: 10 μL RNP complex and 0.33 μL of 8% phenol red, which was added to the injection mixture for visualization. The mixture was used within 1 h of production and kept on ice for the duration. Preassembled Cas9 RNP was injected into the single cell of one-cell-stage killifish embryos in accordance with microinjection procedures previously described^56^. For each target locus, >50 embryos were injected. Embryos were maintained as described above in **“**African turquoise killifish care and husbandry.” Founder animals were hatched, and PCR amplification of genomic DNA from fish tail clips was performed. For this, we followed a previously described protocol ^158^. Briefly, for tail clips, caudal fin clips were taken from larval (1 day after hatching) to adult fish. Tissue was digested in 30 μL DirectPCR Lysis Reagent (Mouse Tail) (Viagen, 102 T) with 40 μg/mL Proteinase K (Invitrogen, 25530049) at 55°C for 2 h followed by 100°C heat inactivation for 10 min. This solution was used as a template for PCR amplification with the following PCR reaction mixture (20 μL): 3 μL crude tissue lysis, 1 μL 10 μM primers (IDT), 10 μL 2x GoTaq Master Mixes (Promega, M7123), and 6 μL water. The PCR was run for 30–42 cycles. PCR amplification of the genomic DNA was sent for sequencing (Molecular Cloning Laboratories, MCLAB) to confirm the editing and/or frameshift mutation. Founder animals that displayed a high level of sequence heterogeneity around the guide were bred to wildtype GRZ killifish. The resulting F1 animals were bred if predicted to have a frameshift mutation within the neuropeptide encoding gene, determined from the Synthego ICE Analysis tool (Synthego Performance Analysis, ICE Analysis. 2019.v3.0). Frameshift mutations (between 2 and 38 bp deletions; **Supplementary Table 1**) were confirmed by Sanger sequencing of genomic DNA from homozygous F2 animals. Unless otherwise noted (**Supplementary Table 1**), selected neuropeptide mutants had a frameshift mutation either before or within the functional neuropeptide, which likely resulted in a loss of function as the neuropeptide sequence would be scrambled and exhibit a premature stop codon that could promote nonsense-mediated mRNA decay.

### Assessment of killifish length, weight and lifespan

To generate large cohorts for lifespan studies, harem breeding was performed during which one male was bred with 3 to 10 females of the same genotype. Animals were bred for 8–24 h followed by embryo collection. Embryo maintenance and hatching were done as described above. After hatching, two fry were placed per 0.8-L tank (Aquaneering ZT080, San Diego) and fed freshly hatched brine shrimp twice a day for 4 weeks. At 4 weeks of age, all fish (male or female depending on experimental condition) were given identifiers and enrolled in experiments to assess size at sexual maturity and lifespan. For body length assessment, 4-week-old fish were placed individually in 1.8-L tanks (Aquaneering ZT180, San Diego) filled with a 1-inch depth of system water, and images were taken with a bird’s eye view of the tank using a digital camera positioned at a fixed height above the tank. A ruler was placed under the tank for scale throughout the imaging session. Fry size was assessed in a similar manner (i.e., with a ruler and digital camera on a Leica M165FC Stereo Microscope). Animal length was assessed for each fish *post hoc* by marking five points along the body line and summing the length between each point using a custom python script. After body length assessment, individually housed fish in 1.8-L tanks (Aquaneering ZT180, San Diego) were placed on the circulating aquatic system (described above). For body mass measurements at either 4 weeks or 4 months of age, a 1.8-L tank (ZT180; Aquaneering, San Diego, CA, USA) containing 250 mL of system water was placed on a precision balance (OHAUS Adventurer ARC120 precision balance, OHAUS Corporation, Pine Brook, NJ), and the balance was tared. Each fish was gently blotted on a paper towel, placed individually in the tank, and weighed. When body mass and body length were measured in the same animals at the same age, body mass index (BMI; g/cm^2^) was calculated as body mass divided by body length squared, and Fulton’s body condition factor (*K*; g/cm^3^) was calculated as body mass divided by body length cubed.

Unless otherwise noted, for lifespan experiments, adult fish (>4 weeks old) were fed dry fish food (Otohime fish diet, Reed Mariculture, Otohime C1) using the ZF ONE zebrafish feeder (Danio Lab), which delivers 20–50 mg of Otohime fish diet into each tank per feed. Adult fish were fed 3 times a day on weekdays and 2 times a day on weekends. For both the lifespan experiment testing replication of the *AgRP* knockout and *GAL* knockout genotypes and the lifespan experiment testing replication of the *NMUR1a* knockout genotype, custom programmable automated feeders^80^ were used to deliver seven feedings each day (during the 12-h light period) at fixed times for a total of 35 mg of Otohime fish diet into each tank per day. This alternative feeding paradigm was used in an effort to decrease the variability that a manual feeding regime could potentially introduce. Daily checks of fish health and water flow were done. Fish were monitored daily until death. Dead fish were removed from the tank and photographed with a ruler to assess fish size at death. Animals were censored if they died prematurely (≤ 48 days old, see below for rationale for this cutoff), showed signs of severely disrupted buoyancy (belly slider) early in life, jumped from the tank or went missing, were removed from the lifespan study for breeding (a rare occurrence), or if there was a significant water flow issue (e.g. no water flow for a prolonged period). The premature-death cutoff was an operational criterion intended to exclude mortality occurring before sexual maturity (≤ 28 days old) or during acclimation to adult housing conditions (28-48 days old). At 28 days of age, animals were transferred to adult housing (0.8L larval tank to 1.8L adult tank transition) and switched from freshly hatched brine shrimp to dry fish food. Deaths occurring during the subsequent 20-day acclimation period were therefore classified as premature. Censored animals are indicated in **Supplementary Table 2**, **Supplementary Table 4**, **Supplementary Table 12** and lifespan curves in **Fig. 1**, **Fig. 2**, **Fig. 4**, and **Extended Data Fig. 9** as small vertical notches crossing the main lifespan lines indicate censored animals.

Recruitment for the lifespan experiments comparing *NMUR1a* knockout, *NMUR2* knockout, and *NMU* knockout with a matched wildtype control group (**Extended Data Fig. 9b-d**) was done in a rolling manner with three separate groups with 28 days between hatching the first and second groups and 15 days between hatching the second and third group. This was done to enable sufficient power for the experiment comparing four different genotypes with the following genotype numbers per group: wildtype (group 1, n = 29; group 2, n = 24; group 3, n = 18, for a total of n = 71 wildtype animals), *NMU* knockout (group 1, n = 24; group 2, n = 10; group 3, n = 14, for a total of n = 48 *NMU* knockout animals), *NMUR1a* knockout (group 1, n = 26; group 2, n = 28; group 3, n = 17, for a total of n = 71 *NMUR1a* knockout animals), and *NMUR2* knockout (group 1, n = 26; group 2, n = 17; group 3, n = 15, for a total of n = 58 *NMUR2* knockout animals). During the course of this lifespan (**Extended Data Fig. 9b-d**), the aquatics system experienced significant bryozoan overgrowth. Bryozoans were manually removed from the aquatic sump weekly, and tanks exhibiting visible bryozoan growth were replaced with clean tanks. Following completion of the experiment, the aquatics system was bleached. Despite efforts to control bryozoan proliferation, we cannot exclude the possibility that the overgrowth resulted in suboptimal housing conditions that influenced lifespan in this cohort.

During the last 2 months of the repeat lifespan comparing *NMUR1a* knockout with a matched wildtype control group depicted in **Fig. 4c-d**, several fish in the aquatic system exhibited symptoms compatible with a digestive tract infection. One wildtype animal in the lifespan cohort showed phenotypes consistent with a digestive tract infection, which is indicated in **Supplementary Table 12**.

For the lifespan screen, each genotype and matched wildtype cohort was compared for both lifespan and body length measurements. For length measurements, an unpaired one-way ANOVA with Dunnett’s post-hoc test was used for comparing each set of genotypes to their matched wildtype control group all using Prism 10. For lifespan screening, Kaplan–Meier survival curves were plotted. For pairwise comparisons and completeness, both the log-rank (Mantel–Cox) and Wilcoxon test were performed either in Prism 10 or in Python using the logrank_test function in the lifelines package (with Wilcoxon weighting applied for the Wilcoxon test) to compare each individual genotype to its matched wildtype control. For screening, *P*-values were not adjusted for multiple comparisons.

For validation and testing the impact of loss of *NMU* in females, we compared the *NMU* knockout animals with the matched wildtype cohort (**Supplementary Table 4**). For validation of the impact of loss of *NMU* in males, larger cohort sizes were tested (n = 43 wildtype; n = 43 *NMU* knockout). For body length, weight, BMI, and *K*, an unpaired nonparametric Mann–Whitney test was used for comparing *NMU* knockout animals to the matched wildtype control group using Prism 10. For lifespan, Kaplan–Meier survival curves were plotted. For statistical comparisons, the log-rank Mantel–Cox statistical test was performed in Python using the logrank_test function in the lifelines package (with Wilcoxon weighting applied for the Wilcoxon test).

For validation of *AgRP* knockout and *GAL* knockout, we compared the *AgRP* knockout and *GAL* knockout animals with the matched wildtype cohort (**Supplementary Table 4**) (n = 40 wildtype; n = 40 *GAL* knockout; n = 40 *AgRP* knockout). For lifespan, Kaplan–Meier survival curves were plotted. For statistical comparisons, the log-rank Mantel–Cox statistical test was performed in in Python using the logrank_test function in the lifelines package (with Wilcoxon weighting applied for the Wilcoxon test).

For testing and validation of *NMU* knockout, *NMUR1a* knockout and *NMUR2* knockout, we first compared the *NMU* knockout*, NMUR1a* knockout, *NMUR2* knockout animals with a matched wildtype cohort (**Supplementary Table 12**) (n = 71 wildtype; n = 48 *NMU* knockout; n = 71 *NMUR1a* knockout; n = 58 *NMUR2* knockout). We then performed a replicate lifespan comparing *NMUR1a* knockout with a matched wildtype cohort (**Supplementary Table 12**) (n = 33 wildtype; n = 28 *NMUR1a* knockout). For body length, weight, BMI, and *K*, statistical-significance across genotypes was evaluated using a Kruskal–Wallis rank-sum test using Prism 10. For lifespan analyses, Kaplan–Meier survival curves were generated, and restricted mean survival time (RMST) was calculated using a truncation time of τ = 250 days. For statistical comparisons, the log-rank Mantel–Cox statistical test was performed in in Python using the logrank_test function in the lifelines package (with Wilcoxon weighting applied for the Wilcoxon test).

### Hazard rate estimation and sensitivity analysis

Age-specific hazard rates^76–79^ were estimated as the number of deaths divided by the cumulative fish-days at risk within discrete age intervals. Hazard estimates were calculated using either a fixed age-bin width (20-day: **Fig. 2e-g**, **Fig. 4d, Extended Data Fig. 9e-g**; 11-day: **Extended Data Fig. 2f**) or multiple age-bin widths (10–24 days; **Extended Data Fig. 2b-d**) to assess sensitivity to age discretization. For the sensitivity analysis, individuals were resampled with replacement within genotype in 200 bootstrap replicates, and every candidate bin width was evaluated for each replicate. For each genotype, unweighted linear regressions of ln(hazard) against interval midpoint were fitted with intervals containing at least one death. For visualization, median fitted ln(hazard) values and 10–90^th^ percentile ranges were calculated across bootstrap-replicate and bin-width combinations.

### Reverse transcription followed by quantitative PCR (RT-qPCR)

To assess the impact of mutation on the endogenous expression level of *NMU*, RNA isolates from whole brain samples from 4–6 male wildtype and *NMU* knockout animals per condition (2-month and 4-month-old) were used as described in *Organ harvesting* and *RNA isolation*. For each sample, 1 μg of RNA was reverse-transcribed using the High Capacity cDNA Reverse Transcription Kit (Applied Biosystems, 4368814) according to the manufacturer’s instructions. cDNA was diluted 1:10 and used for qPCR on a ABI QuantStudio 12 K Flex RT-PCR System using SYBR Green PCR Master Mix (Applied Biosystems, 4309155) according to the manufacturer’s instructions. Beta actin (*ACTB*), glyceraldeyde-3-phosphate dehydrogenase (*GAPDH*), and elongation factor 1-alpha (*ELFA*) were used as housekeeping genes for normalization (using the geometric mean of all three housekeeping genes), as done previously^55^. Primer pairs for *NMU* and all housekeeping genes were designed such that they are separated by at least one intron. Given the extension time for the qPCR, this should eliminate amplification from any potential contaminating genomic DNA. For all primer sets used, we observed a single peak in the melt curve indicating a single amplification product. Primer sets used show no amplification in the no RT control. The amplification efficiency of all qPCR primer sets used was within the acceptable range of 90%–110%. All primer sequences are listed in **Supplementary Table 1**.

### Longitudinal behavioral tracking

We recently established a behavioral tracking platform to continuously monitor naturalistic behavior^101^. We used this system to determine how knocking out *NMU* impacts adult behavior. Details of the behavioral tracking and recording setup are described in^101^. Briefly, animals were individually housed after sexual maturity in 2.8-L tanks (Aquaneering, ZT280 San Diego) in a custom-built table rack system and continuously monitored by overhead mounted Basal industrial cameras (aca2040, monochromatic, 2048 x 1536, Basler AG, Germany) with attached lenses (M0824-MPW2, Computar, USA) and infrared filters (Nr.2.3). Each recording camera included up to 12 distinct animals because there are 12 tanks within the field of view of a single camera. Recordings were run continuously capturing at 20 frames per second (fps) run through the Motif Video Recording System (loopbio, Austria). Custom-built infrared backlighting (LLPX-750X750-850-CSM, Smart Vision Lights, USA) was fixed under the tanks. IR lighting and filters were used to allow for recordings throughout the 12-h day/12-h night lighting cycle. To track animals throughout recordings, deep learning-based keypoint tracking was performed using Loopy Video Analysis and Tracking software (loopbio, Austria) to specifically monitor six key points (snout, midbody, endbody, tail, fan, and sidebody) along the killifish body. To unbiasedly identify behaviors, we used an analysis pipeline described in Bedbrook *et al.*^101^. Briefly, we extracted ‘behavioral syllables’—short behavioral motifs^102,103^—using a Gaussian hidden Markov model (HMM), and to analyze behavioral syllable dynamics across age, we used tensor component analysis (TCA)^104^.

After adolescence, wildtype and matched *NMU* knockout male killifish were placed into standard 2.8-L tanks (Aquaneering, San Diego, USA). Fish were enrolled in rolling cohorts due to space constraints: Cohort 1 (67-139 days old; *NMU* knockout n = 10; WT n = 11), Cohort 2 (51-85 days old; *NMU* knockout n = 15; WT n = 15), Cohort 3 (51-139 days old; WT n = 10). Animals lived in the same tank throughout the recording period, and recordings were collected continuously (20 fps) for 23-h, 59-min, and 30-s each day. The animals received seven feedings each day (during the 12-h light period) at fixed times using custom programmable automated feeders^80^. Fish were visually monitored daily for overall health and tanks were monitored daily for cleanliness. If tanks showed a buildup of detritus, they were manually cleaned with Plastic Pasteur Pipettes (Global Scientific, USA). Throughout recordings, key environmental parameters e.g., room lighting, room temperature, water temperature, water salinity, and water pH were monitored and controlled. Water parameters were regulated through the central filtration recirculating system (Aquaneering, San Diego, USA).

#### Keypoint tracking

To track animals throughout recordings we used Loopy Video Analysis and Tracking software (loopbio, Austria). Specifically, six key points (snout, midbody, endbody, tail, fan, and sidebody) along the killifish body were manually annotated in 11,100 frames of video recording of individual fish of diverse age and cohort and at different times of day. Not all key points were visible in each frame depending on the animal’s body positioning. Deep convolutional neural networks were trained using manual annotations to predict key point positions for fish in unseen frames using Loopy Video Analysis and Tracking software (loopbio, Austria). Trained models were used to predict the x- and y-coordinates for each visible key points in all frames of the recordings using Loopy Video Analysis and Tracking software (loopbio, Austria). For individual tanks, if duplicate key points were detected (e.g., two snouts) due to a tracking mistake, that frame of the recording was dropped for that animal.

#### Pose features

We measured the following locomotor and physiological features from the key point tracking data. Pose features were calculated across all frames. Then, depending on the feature, the mean and/or standard deviation of each was evaluated over a rolling window of 10 frames resulting in a 57-dimensional vector per frame describing all pose dynamic features:

##### Coordinates

Raw x-/y-coordinates for each key point were shifted such that the origin was the bottom left corner of each tank, and key point coordinates were rotated so that all tanks were oriented in the same direction (i.e., feeding side was the same for all fish).

##### Velocity

Median velocity was calculated for the snout key point after first filtering data using scipy.signal.lfilter to alleviate the impact of key point jitter.

##### Acceleration

Acceleration was calculated for the snout key point after first filtering data using scipy.signal.lfilter to alleviate the impact of key point jitter.

##### Dispersion

The dispersion area is the area of the smallest bounding circle enclosing the snout key point within a defined time window. The set time window length is 2 seconds (i.e., 40 frames). Dispersion was calculated using the maximum and minimum x- and y-coordinates of the snout within the select time window.

##### Bounding area

The bounding area is the smallest bounding circle enclosing all visible key points of the whole fish in a set time window (2 seconds i.e., 40 frames). The bounding area is then centered at zero by subtracting the mean and normalized by the mean bounding area for that day.

##### Normalized body length

Body length was calculated by summing the length of each body segment snout to midbody, midbody to endbody, endbody to tail, and tail to fan to get full body length. To calculate normalized body length, the body length was then centered at zero by subtracting the mean and normalized by the mean body length for that day.

##### Body segment proportions

The proportion of an animal’s body length from the tail-fan segment was measured.

##### Key point count

A binary count was made of whether each key point was visible or not in a given frame (i.e., one if visible, zero if not visible). This was done for all key points.

##### Snout distance from tank edge

Positioning of the fish in the center vs. tank edge is important in differentiating several key behaviors (e.g., glass surfing behavior). Thus, we calculated the distance of the snout from the nearest tank edge.

##### Heading direction

Heading direction is the direction of the vector from midbody to snout.

##### Body connectivity

Body connectivity is the angle between body segments. For example, the angle between snout-midbody-endbody (alpha1), the angle between midbody-endbody-tail (alpha2), and the angle between the endbody-tail-fan (alpha3) body segments.

##### Body curvature

Body curvature is the local tangent direction at each key point – midbody (theta1), endbody (theta2), and tail (theta3) relative to heading. Tangent angles are positive when pointing toward the animal’s left side and negative when pointing toward the animal’s right side.

##### Reversal

Reversal is the dot product of the heading direction and the snout velocity vector. For this determination, smoothing of the key-point coordinates was done first by a rolling average over a 10-frame window.

##### Active vs inactive

We defined inactivity based on dispersion. If the dispersion area was similar to the movement expected from key point jitter over the course of 2 seconds (threshold for dispersion area is 50 pix^2^), then the animals was determined to be inactive.

##### Sleep

Sleep is behaviorally defined in zebrafish as periods of inactivity lasting 1 minute or longer^159^. If the animal maintained this inactive state for greater than 1 minute, it was considered sleeping.

##### Body size

The average pixel distance between the snout, midbody, endbody, tail, and fan key points was determined each day.

#### Food consumption

Food consumption was also assessed, blinded for genotype, by manually scoring if animals completely consumed the available food for each of the 7 feedings over a day within a 4-min window (the period during which killifish normally eat all their food) after the food drops into the tank.

#### Hidden Markov model (HMM) for behavioral syllables

For details on the modeling of behavioral syllables, see^101^. Briefly, we infer stereotyped, reused behavioral syllables from pose features by fitting a Gaussian hidden Markov model (HMM) to a dimensionality-reduced representation of the 57 pose features (i.e., the top 15 principal components) smoothed with a 10-frame moving average filter. For training we utilized a custom JAX implementation of stochastic EM for hidden Markov models (https://github.com/lindermanlab/scalable-gaussian-hmm)^102,103^. One hundred hidden states were used for analysis. Behavioral syllables were predicted for the whole dataset using the fitted HMM for downstream analysis.

#### Tensor component analysis (TCA)

For dimensionality reduction of daily behavioral data, we used tensor component analysis (TCA), using methods and software described in detail in Williams A.H., *et al.*^104^ (https://github.com/neurostatslab/tensortools/). Nonnegative TCA models were trained using 100 behavioral syllables binned at 10 min resolution for all animals and all days of recording. For binning, the occurrence of each behavioral syllable was counted over 12000 frames (10 min). Behavioral syllable use was normalized to range between zero and one across the whole dataset to avoid bias due to highly used behavioral syllables. Data were organized into an *N* × *T* × *K* tensor with *N* = 100 behavioral syllables recorded at *T* = 144 time bins/day over *K* = # animals × # days of recording/animal. As in Bedbrook *et al.*^101^, we trained a 45-component TCA model for downstream analysis.

#### Regression models (i.e., behavioral clocks) to predict age

We trained behavioral clocks based on longitudinal behavioral data from independent cohorts of wildtype male killifish (n = 95) previously described^101^. A random forest regression model was trained on high-dimension behavioral data to predict chronological age. Briefly, the model was designed so that each day is described by a vector of 45 TCA-derived age factors (no smoothing or standardization was performed) and then predicts the animal’s age. A random forest regressor was trained on tracking data from independently collected cohorts of wildtype male animals using sklearn.ensemble.RandomForestRegressor with n_estimators = 500 and default parameters and then evaluated on a held-out test set of unseen animals (total of 36 held-out wildtype animals). Using this model, we predict chronological age of the *NMU* knockout and wildtype animals across three cohorts whose behavior was collected within this study. None of these animals were used in training of the behavior clock model. Model predicted age for *NMU* knockout and wildtype animals was then evaluated by both Pearson correlation and median error across all ages. Statistically significant differences between model predicted age of *NMU* knockout and wildtype animals was assessed using the unpaired nonparametric Mann–Whitney test.

### Organ harvesting and analysis for histology

For brain, liver, and intestine sectioning, organ samples were collected from 1- to 5-month-old animals. Animals were first deeply anesthetized using one of two methods: (1) rapid chilling in ice-cold system water or (2) tricaine (100 mg l−1 system water, pH ∼7, titrated with sodium bicarbonate), until operculum movement slowed and the fish was unresponsive to touch. Tricaine was used for experiments shown in **Fig. 4n-o**, all other experiments used rapid chilling. Once deeply anesthetized, animals were perfused with 1x PBS (Corning, 21–040-CV) following a previously described protocol^115^ using a syringe pump (KD Scientific, Legato 210 Series, 788210) for hands-free depression of the perfusion syringe. One brain sample (shown in **Extended Data Fig. 8a**) was not perfused and instead the brain was dissected in ice-cold 1xPBS (Corning, 21–040-CV) directly after euthanasia. Intestine samples were gently flushed three times with 1 mL of ice-cold 1 x PBS to remove luminal contents and then cut longitudinally into the flat orientation for fixation. Brains, livers and intestines were dissected in ice-cold 1xPBS (Corning, 21–040-CV), fixed overnight in 4% paraformaldehyde in PBS (Santa Cruz Biotechnology, SC281692) at 4°C and then washed for 12 h in 1x PBS (Corning, 21–040-CV) at 4°C with three washes. After fixation, intestine samples were rolled in the Swiss Roll configuration^160^. For storage, samples were dehydrated through a graded methanol series consisting of 25%, 50%, and 75% (v/v) methanol in 1x PBS, followed by 100% methanol, with each incubation performed for approximately 10 min on ice. Organs were then stored in 100% methanol at −80°C until sectioning. For the liver samples shown in **Fig. 4n-o**, entire animals were stored in 100% methanol and livers were dissected followed by rehydration and sectioning. Additionally for liver samples in **Fig. 4n-o**, all steps for all animals were done together to avoid batch effects.

For cryosectioning, samples stored in methanol were rehydrated through a graded methanol series consisting of 75%, 50%, and 25% (v/v) methanol in 1x PBS, followed by 100% 1x PBS, with each incubation performed for approximately 10 min on ice. Fixed samples were then cryoprotected in 30% sucrose (Sigma-Aldrich, S3929) in 1x PBS at 4°C overnight or until the tissue sank. Organs were then embedded in Tissue-Plus OCT (Fisher Scientific, 23-730-571) in plastic embedding molds. Organs were frozen at −80°C for at least 4 h and sectioned using a cryostat (Leica CM3050 S). Sections were mounted on glass slides (Fisher Scientific, 12-550-15), dried at room temperature for ∼15 min, and stored at −20°C. Brain and intestine samples were sectioned at a thickness of 50–100 μm, whereas liver samples were sectioned at a thickness of 20–25 μm.

### Whole-mount organ clearing

For whole-mount organ clearing, extracted whole brain samples from perfused, anesthetized 1-month-old animals were fixed overnight in 4% paraformaldehyde in 1x PBS at 4°C and then washed for 12 h in 1x PBS at 4°C with three washes. Fixed brain samples were crosslinked in a SHIELD hydrogel^161^ overnight in 1%–2% SHIELD epoxide reagent (GE38; CVC Thermoset Specialties of Emerald Performance Materials) in 0.1 M carbonate buffer (pH 8.3) at 37°C and then washed three times for 1 h each in 1x PBS at 37°C. Samples were cleared for 12–48 h (depending on brain size) in 4% sodium dodecyl sulfate (SDS) at 37°C until optically translucent and then washed three times for 1-h intervals in 1x PBS with 0.1% Tween-20 (PBST) at 37°C in preparation for staining.

### *In situ* hybridization by hybridization chain reaction (HCR) in sections

For *in situ* hybridization, we used hybridization chain reaction (HCR) following a previously described protocol^162^. First, hybridization probes were designed according to the split initiator approach of third-generation *in situ* hybridization chain reaction^163^, which enables automatic background suppression. We used a previously designed *ELAVL3* probe^55^ and also designed new split probes for *NMU*, *NMUR1a, NMUR1b, NMUR2*, *GH*, *POMC*, *CD45*, *MARCO*, and *MPX* based on the killifish mRNA sequence (**Supplementary Table 5**). These probes were all 22-nucleotide-long DNA antisense oligonucleotides, which were synthesized by IDT (200 μM in RNAse-free H_2_O). Dye-conjugated hairpins (B1-647, B3-488 and B5-546) were purchased from Molecular Instruments. Slides were washed in 1x PBS at room temperature to remove residual OCT. Slides were dehydrated and permeabilized in prechilled 100% methanol (Sigma-Aldrich, HPLC grade) with 1% Triton X-100 (Fisher Scientific, BP151) at −20°C for 15 min followed by washing three times in 2X saline sodium citrate (SSC) buffer with 0.1% Tween-20 (2x SSCT; made from 20x SSC, ThermoFisher, AM9763) at room temperature for 30 min each. Slides were equilibrated in hybridization buffer (2x SSCT, 10% (w/v) dextran sulfate [Sigma Aldrich, D6001], 10% [v/v] formamide [Thermo Fisher, AM9342]) for 30 min at 37°C. Slides were then hybridized with split probes in hybridization buffer at a probe concentration of 4 nM overnight at 37°C. Slides were then washed two times in 2x SSCT and 30% (v/v) formamide for 30 min at 37°C. Slides were washed two times in 2x SSCT for 30 min each at room temperature. Slides were preamplified in amplification buffer (Molecular Instruments) for 10 min at room temperature. Dye-conjugated hairpins were prepared according to manufacturer’s instructions. Briefly, they were heated to 95°C for 1 min and then snap-cooled to 4°C. Amplification was performed by incubating slides in amplification buffer with prepared B1, B3 and/or B5 probes at concentrations of 120 nM overnight in the dark at room temperature. In the case of **Extended Data Fig. 8c**, we proceeded with immunofluorescence staining described below. Otherwise, slides were washed 3 times with 2x SSCT for 30 min each. Slices were mounted in ProLong Gold Antifade Mountant for imaging.

### Immunofluorescence staining in sections

For immunofluorescence staining, after the HCR protocol described above, slides were washed once in 1x PBS at room temperature to remove residual OCT. Slides were dehydrated and permeabilized in prechilled 100% methanol (Sigma-Aldrich, HPLC grade) with 1% Triton X-100 (Fisher Scientific, BP151) at −20°C for 15 min, followed by washing in 1x PBS at room temperature. Slides were blocked with 5% normal donkey serum (NDS; ImmunoReagents Inc, SP-072-VX10) and 1% bovine serum albumin (BSA; Sigma, A7979) in 1x PBS (‘blocking buffer’) for 30 min at room temperature. Slides were washed in 1x PBS with 0.1% Tween-20 (PBST) three times for 10 min each, followed by washing in PBS. Slides were incubated in primary antibody (Anti-Chromogranin A, Abcam, ab15160, rabbit) at a 1:1000 dilution in blocking buffer overnight at 4°C followed by washing in PBST three times for 30 min each and then washing in 1x PBS. Slides were incubated in secondary antibody (donkey anti-rabbit IgG, Invitrogen, A10042) at a 1:500 dilution in blocking buffer for 2 h at room temperature followed by washing in PBST three times for 30 min each and then washing in 1x PBS. Slices were mounted in either ProLong Gold Antifade Mountant (ThermoFisher, P36930) or ProLong Gold Antifade Mountant with DAPI (ThermoFisher, P36931) for imaging.

### *In situ* hybridization by hybridization chain reaction (HCR) in whole-mount cleared brain

Cleared brain samples were first washed three times for 1-h intervals in 2xSSCT at room temperature. They were then equilibrated in hybridization buffer (2x SSCT, 10% (w/v) dextran sulfate [Sigma Aldrich, D6001], 10% [v/v] formamide [Thermo Fisher, AM9342]) for 30 min at 37°C. Cleared brain samples were then hybridized with split probes in hybridization buffer at a probe concentration of 4 nM overnight to 24 h at 37°C. Cleared brain samples were then washed two times in 2x SSCT and 30% (v/v) formamide for 30 min at 37°C. Cleared brain samples were washed two times in 2x SSCT for 30 min each at room temperature. Cleared brain samples were preamplified in amplification buffer (Molecular Instruments) for 30 min at room temperature. Dye-conjugated hairpins were prepared according to manufacturer’s instructions. Briefly, they were heated to 95°C for 1 min and then snap-cooled to 4°C. Amplification was performed by incubating slides in amplification buffer with prepared B1, B3, and/or B5 probes at concentrations of 480 nM in the dark at room temperature for 12–48 h. Samples were washed 3 times with 2x SSCT for 30 min each. For imaging, samples were then equilibrated in EasyIndex (RI = 1.52, LifeCanvas Technologies) and mounted.

### Imaging

Brain and intestine samples were imaged using an Olympus FV1200 confocal microscope system running Fluoview software, using a 10×0.6 numerical aperture water immersion Olympus objective. Images were collected at a 5 μm z-step resolution. Entire samples were obtained by mosaic tiling during imaging, reconstructed using Fluoview software, and viewed and analyzed in Fiji and Aivia software. Liver sections were imaged on an inverted Zeiss LSM 900 confocal microscope system (Carl Zeiss Microscopy, Germany) running ZEN blue software (3.0) using a 40×1.4 numerical aperture oil immersion ZEISS objective (Plan-Apochromat 40x/1.40 Oil). For each animal, two sections were stained and imaged for *CD45* and *MARCO* and four sections were stained and imaged for *CD45* and *MPX* (we increased the number of sections for *CD45* and *MPX*, because of the sparse nature of *MPX*-positive cells in the liver). For each section, four regions were imaged evenly spaced along the length of the liver section. X-, y- and z-coordinates of each region were first programed using the DAPI channel only to avoid any bias. At each selected region, we acquired a z-stack of 9 slices with 0.75-μm step size and a 32 μm pin hole. Three channels were imaged: Alexa 546 (577/603; 1.5% laser intensity, master gain: 775V, detector offset: 256, detector digital gain: 1.0); DAPI (353/465; 1% laser intensity, master gain: 650V, detector offset: 256, detector digital gain: 1.0); and Alexa 647 (653/668; 8.0% laser intensity, master gain: 650V, detector offset: 512, detector digital gain: 1.0).

### Image quantification for immune cells

Immune cells were quantified by blinded manual counting. Automated immune-cell segmentation methods did not perform well given the projections present on many immune cells, particularly macrophages. For each z-stack, we generated a maximum-intensity projection (MIP) in Fiji (version2.3.0/1.53f). Each MIP was then loaded into QuPath (version 0.7.0), and nuclei were segmented using a nuclear mask created from the DAPI channel (DAPI threshold, 2,000; minimum area, 5 µm²; maximum area, 150 µm²; watershed post-processing enabled). The nuclear masks were then expanded by 2 µm to estimate cell boundaries. In QuPath, we manually annotated cells as positive for *CD45*, *MPX*, or *MARCO*, depending on the staining combination used for the tissue section (sections were co-stained for either *CD45*/*MPX* or *CD45*/*MARCO*). To be counted as *MPX*-positive or *MARCO*-positive, a cell needed to contain ≥4 *MPX* or ≥4 *MARCO* mRNAs, respectively, within approximately 2 µm of the nucleus. We classified an *MPX*-positive cell as a neutrophil and a *MARCO*-positive cell as a macrophage. To evaluate the total number of neutrophils and macrophages per animal, we summed the counts across all four imaged regions per tissue section and then across all imaged sections (two sections for *CD45*/*MARCO* staining or four sections for *CD45*/*MPX* staining). To calculate the proportions of neutrophils and macrophages, we similarly summed the total cell counts across all four imaged regions per tissue section and then across all imaged sections. The proportion of each cell type was calculated by dividing the total number of that cell type by the total cell count for that animal. The use of maximum-intensity projections could lead to the misassignment of *MARCO* or *MPX* mRNAs to nonimmune cells, and overlapping DAPI signals from different z-slices could be erroneously counted as a single cell. The immune cell quantification data are included in **Supplementary Table 11**. One wildtype animal was excluded from CD45/MPX quantification due to tissue detachment from the slide during processing. CD45/MARCO staining from this animal was unaffected and included in the analysis.

### Organ harvesting for transcriptomics

Animals were fasted for 24 h before organs were harvested. Animals were euthanized by rapid chilling in ice-cold system water. Organs were immediately dissected on ice-cold Sylgard-coated Petri dishes filled with ice and covered in plastic wrap, following previously described methods^115^. Organs were snap-frozen in liquid nitrogen immediately after harvesting and stored at −80°C until RNA isolation. Skin samples (1 cm x 1 cm) were collected from the caudal fin. RNA sequencing was performed on eight organs (brain, heart, intestine, kidney, liver, skin, spleen, and testis) in wildtype and *NMU* knockout males. For multi-organ dissections across age, organs were harvested from wildtype and *NMU* knockout animals at young (2 months) and old (4 months) ages, with 4–6 animals per age and genotype.

### RNA isolation

RNA was isolated from organs using QIAGEN RNeasy Mini kit (QIAGEN, #74106), following protocols previously described^80^. Briefly, organs were transferred to 1.2-mL Collection Microtubes (QIAGEN, 19560) on dry ice to reduce tissue thawing. Autoclaved metal beads (QIAGEN, 69997) and 700 µL of QIAzol (QIAGEN, 79306) were added to each tube followed by tissue homogenization on a TissueLyserII machine (QIAGEN, 85300) at 25 Hz, 5 min each, at room temperature. Lysates was transferred to 1.5-mL tubes, and 140 µL chloroform (Fisher Scientific, C298-500) was added followed by vortexing and incubation at room temperature for 2–3 min. Lysates were then centrifuged at 12,000×*g* at 4°C for 15 min. The aqueous phase was mixed with 350 µL ethanol (200 Proof, Gold Shield Distributors, 412804) and then transferred to RNeasy columns from the RNeasy RNA Purification Kit (QIAGEN, 74106). The mixture was transferred to the RNeasy column, washed with 350 µL RW1 buffer (provided by the RNeasy Mini kit), and treated with DNase I (QIAGEN, 79256) at room temperature for 15 min following the kit’s protocol. The column was washed two times with 500 µL RPE buffers, and the RNA was eluted with 50 µL nuclease-free water (Invitrogen, #10977023). RNA quality and concentration were measured using an Agilent 2100 Bioanalyzer and the Agilent Nano Eukaryotic RNA Kit (Agilent, #5067-1511). All bioanalyzer assays were performed by the Stanford Protein and Nucleic Acid Facility.

### Multiorgan RNA-sequencing analysis

#### cDNA library generation and sequencing using BRB-seq for RNA barcoding

Organ RNA samples were prepared following manufacturer recommendations for the BRB-seq platform with the Mercurius™ Protocol (Alithea Genomics) for bulk RNA barcoding and sequencing. Briefly, RNA concentration was determined by using the Qubit 1X dsDNA High Sensitivity Assay Kit (Thermo Fisher, 797 Q33231) and RNA from each sample were reverse transcribed in a 96-well plate with unique barcoded oligo-dT primers (RNA: 0.24 µg/sample). Double-stranded cDNA was generated by second-strand synthesis via the nick translation method. The concentration was measured by Qubit and prepared for tagmentation using the Tn5 transposase preloaded with adapters for library amplification. The cDNA library was prepared for Illumina sequencing and sequenced on an Illumina NovaSeq 6000 (2×150 bp paired-end) by Novogene (Novogene, Beijing, China) (sequencing depth of >16 million pair-end reads/sample).

#### RNA-sequencing data processing pipeline

Adaptors were first trimmed from raw sequencing FastQ files using Cutadapt (version 3.1) for removing the last 122 bases of each read (with parameters -u −122) followed by quality assessment using FastQC (version 0.11.9). Processed reads were then aligned to the African turquoise killifish reference genome (Nfu_20140520, GCF_001465895.1^164^), and the gene read count and UMI count matrices were created using STAR (version 2.7.1a) with parameters adjusted according to recommendations for the BRB-seq platform with the Mercurius™ Protocol (Alithea Genomics) including:

*--soloCBwhitelist*: text file with list of barcodes used by STAR for demultiplexing.

*--soloCBstart:* start position of the barcode in the R1 fastq file = 1.

*--soloCBlen:* length of barcode = 14

*--soloUMIstart:* start position of UMI = 15

*--soloUMIlen:* length of UMI = 14

The two sequencing batches had 87.5% and 88.1% of reads mapping uniquely to the genome. Raw gene expression values were then normalized using DEseq2 (version 1.36.0) excluding genes < 20 counts across samples.

Differential expression analysis was performed separately for each organ. To compare young and old wildtype animals, only wildtype samples were analyzed using the DEseq2 design ‘∼ age’ (**Supplementary Table 6**). To compare young *NMU* knockout and young wildtype animals, only young samples were analyzed using the DEseq2 design ‘∼ genotype’ (**Supplementary Table 7**). To compare old *NMU* knockout and old wildtype animals, only old samples were analyzed using the DEseq2 design ‘∼ genotype’ (**Supplementary Table 8**). For PCA, genes with fewer than 20 counts across all samples were excluded, followed by variance stabilizing transformation (vst function in the DEseq2 package). When the two sequencing batches were combined to compare transcriptomes across organs, batch effects were removed using removeBatchEffect (limma package version 3.52.4) for PCA. Significantly differentially expressed genes (padj<0.05) between livers of old *NMU* knockout and age-matched wildtype animals were analyzed using Ingenuity Pathway Analysis (IPA; QIAGEN) to identify predicted upstream regulators.

#### Enrichment analysis

To perform Gene Ontology (GO) enrichment analysis for significantly differentially expressed genes between groups, we used the enrichGO function in the clusterProfiler package (version 4.4.4). We ran the analysis on genes significantly upregulated with *NMU* knockout in old animals (padj<0.05 & log2FoldChange>0), and on genes significantly downregulated with *NMU* knockout in old animals (padj<0.05 & log2FoldChange<0). Significant GO terms (padj<0.1) for each organ are included in **Supplementary Table 9**. Gene set enrichment analysis (GSEA) was performed using the fgsea package (version 1.22.0), focusing on GO pathways. For each separate organ, genes were ranked by sign(log2FoldChange)*(-log10(padj)). Each killifish gene was assigned to its human ortholog (best hit protein with BLASTp E-value<1e-3). Killifish genes with no human ortholog were removed. Where multiple killifish paralogs were present for a single human ortholog, the killifish paralog with the smallest adjusted p-value was kept. Enrichment analysis was run using the Bioconductor annotation data package (org.Hs.eg.db v3.15.0). The *P*-values of the enriched pathways were adjusted for multiple-hypotheses testing using the Benjamini–Hochberg method. Significant pathways from GSEA (padj<0.1 with ≥4 leading edge genes) for different organs are included in **Supplementary Table 10** and shown in **Extended Data Fig. 15e**. Significant pathways from GO enrichment analysis (padj<0.05) in the liver and intestine are shown in **Fig. 4i** and **Extended Data Fig. 17a**, respectively.

### Blood glucose measurement

Adult male killifish were kept fasting for approximately 24 h (animals were fed the day before blood glucose assessment [last feeding around 3:00 PM]). On the day of blood glucose assessment, animals missed their morning feeding and midday feeding, and blood glucose was assessed between 1:30 and 3:30 PM. A 24-h fast was chosen because this was most consistent with the design of the RNA-sequencing experiment, where animals were kept fasting for 24 h before organs were harvested. Fasting blood glucose of young (2-month-old) wildtype (n = 6) and *NMU* knockout (n = 5) animals was tested. Fasting blood glucose was also tested in older (4- to 5-month-old) wildtype and *NMU* knockout animals in two independent experiments. In the first experiment, there were n = 4 wildtype and n = 5 *NMU* knockout animals. In the second experiment, there were n = 6 wildtype and n = 6 *NMU* knockout animals. Fasting animals were euthanized by rapid chilling in ice cold system water. Immediately after euthanasia, animals were transferred on a piece of gauze to carefully dry off their body. Animals were bisected at their trunk directly adjacent to their dorsal fin (on the caudal side, as previously described^165^). Blood was collected from the caudal vein by a microcapillary tube^165^, and 2 µL of blood was immediately used to determine blood glucose concentration (mg/dL) using the glucometer Accu-check guide (Roche, model 923), following the manufacturer’s instructions. Plots were generated using Prism 10 and statistically significant differences between samples were assessed using the unpaired nonparametric Mann–Whitney test.

### Western blots

Animals were fed both brine shrimp and dry food 2 h prior to liver harvesting. Animals were euthanized by rapid chilling in ice cold system water. The livers were immediately dissected on ice-cold Sylgard-coated Petri dishes (filled with ice and covered in plastic wrap) and were snap-frozen in liquid nitrogen after harvesting (stored at −80°C until processing). Fresh frozen livers were lysed in 100 μL of in-house prepared lysis buffer containing 50 mM Tris–HCl at pH 8 (ThermoFisher), 150 mM NaCl (Sigma Aldrich), Na-deoxycholate (Sigma Aldrich), 0.5% Triton-X (Sigma Aldrich) in ddH_2_O^166^. cOmplete Protease inhibitor and PhoSTOP (Roche, Basel, Switzerland) were added fresh and tissues were homogenized using a TissueLyser III (Qiagen) twice at 20 Hz for 30 sec with a 2 min break in between in which samples were placed at −20°C. BCA assay (Pierce, Thermo Fisher Scientific) was used to measure the total protein content of each sample. Samples were diluted in the same lysis buffer to achieve a total protein amount of 35 μg. Samples were then boiled at 95°C for 7 min in NuPAGE 4xLDS loading buffer (Thermo Fisher Scientific) containing 1 mM final Dithiothreitol (DTT, Bio-Rad, Hercules, CA, USA). Samples were then loaded onto NuPAGE 4–12% Bis-Tris gradient gels (Invitrogen, Thermo Fisher Scientific) and gels were run in a cold room at 140 V and then blotted onto PVDF membranes using the iBlot2 dry transfer system at P3 (Invitrogen, Thermo Fisher Scientific). Membranes were blocked using 5% BSA (w/v; Sigma Aldrich) diluted in 1xTBS containing 0.1% Tween-20 (TBST, Boston BioProducts) for 1 h at room temperature. Membranes were then incubated with primary antibodies diluted in 1% BSA-TBST [phosphorylated AMPK (p-AMPK), 1:1000, 2535, Cell Signaling Technology; total AMPK, 1:1000, 2532, CST; phosphorylated S6 ribosomal protein (p-S6) (a downstream target of the mTOR signaling pathway), 1:1000, 2211, CST; total S6, 1:1000, 2317, CST; α-tubulin (TUBA4A), 1:5000, T9026, Sigma Aldrich] overnight at 4°C under constant shaking.

For detection, secondary anti-rabbit HRP (for p-AMPK and total AMPK, 401393, Calbiochem) and/or anti-rabbit and anti-mouse IRDYE (LICORbio) antibodies were diluted at 1:10,000 in 1% BSA-TBST and incubated for 1 h at room temperature. Membranes with HRP antibody were exposed to SuperSignal™ West Dura Extended Duration Substrate (ThermoScientific) and images were acquired on LI-COR Odyssey Fc system (LICORbio). Western blot band intensities were quantified using ImageJ software. Band intensities were determined by measuring the area under each peak using the gel analysis function. The intensity of the phosphorylated protein (p-protein) was normalized to the corresponding total protein signal from the same sample to determine the relative phosphorylation level (p-protein/total protein). Normalized values were subsequently expressed relative to the mean of the control group.

### Statistical analysis

Statistical analyses were performed using GraphPad Prism 10, Python, and R, as described in the relevant Methods sections. Unless otherwise indicated, *P* < 0.05 was considered statistically significant. No statistical methods were used to predetermine sample sizes. Animals were assigned to experimental groups according to genotype, and no formal randomization procedures were used. Food-consumption scoring and immune-cell quantification were performed blinded to genotype; all other experiments and analyses were not blinded. For histological quantification, measurements from multiple tissue sections and imaging regions were aggregated for each animal before statistical comparison. Sample sizes, statistical tests, and how data are presented are indicated in the corresponding figure legends.

For lifespan analyses, Kaplan–Meier survival curves were generated, and survival distributions were compared using the log-rank (Mantel–Cox) test. For the initial neuropeptide screen, both log-rank and weighted Wilcoxon survival tests were used to compare each mutant genotype with its matched wildtype control cohort. *P* values from the exploratory lifespan screen were not adjusted for multiple comparisons. Selected lifespan phenotypes were subsequently evaluated in independent validation cohorts using the log-rank test. Restricted mean survival time (RMST) was calculated with a truncation time of 250 days where indicated. Age-specific mortality rates were estimated as the number of deaths divided by the cumulative animal-days at risk within discrete age intervals. Linear regression of log-transformed mortality rates against age was used to visualize age-dependent mortality trends. Sensitivity to age-bin width was evaluated using 200 bootstrap resamples within each genotype across bin widths of 10–24 days, with median fitted values and 10th–90th percentile ranges reported.

For comparisons between two independent groups, statistical significance was assessed using the unpaired, nonparametric Mann–Whitney test, including analyses of body size, blood glucose, immunoblot quantification, immune-cell abundance, and behavioral measurements. For the initial neuropeptide screen, differences in body length across genotypes were assessed using one-way analysis of variance (ANOVA) followed by Dunnett’s multiple-comparisons test against the matched wildtype control. Comparisons of body measurements across multiple NMU receptor mutant genotypes were performed using the Kruskal–Wallis test. RT–qPCR data were analyzed using two-way ANOVA with genotype and age as factors, followed by Bonferroni-corrected post hoc comparisons. Correlations were assessed using Spearman’s rank correlation or Pearson’s correlation, as indicated in the corresponding figure legends.

For RNA-sequencing analyses, differential gene expression was assessed independently for each organ using DESeq2 (version 1.36.0). *P* values were adjusted for multiple testing using the Benjamini–Hochberg procedure, with an adjusted *P* value < 0.05 used to identify significantly differentially expressed genes. Gene Ontology enrichment analysis was performed using clusterProfiler (version 4.4.4), and gene set enrichment analysis (GSEA) was performed using fgsea (version 1.22.0). Enrichment *P* values were corrected for multiple comparisons using the Benjamini–Hochberg method. For Gene Ontology enrichment analysis of differentially expressed genes in the liver and intestine, an FDR-adjusted *P* value < 0.05 was used to identify significantly enriched pathways. For the exploratory multi-organ GSEA, pathways with an FDR-adjusted *P* value < 0.1 were included in downstream analyses.

---

**Supplementary Table 1. Neuropeptide mutant library gRNA, primers, and deletion information.**

**Supplementary Table 2. Census data for all killifish used in lifespans displayed in Figure 1**.

**Supplementary Table 3. Summary statistics for lifespan screen.**

**Supplementary Table 4. Census data for all killifish used in lifespans displayed in Figure 2 and Extended Data Figure 2.**

**Supplementary Table 5. *In situ* hybridization chain reaction probes.**

**Supplementary Table 6. Differential expression analysis comparing young wildtype to old wildtype animals across organs.** Each organ is in a separate sheet.

**Supplementary Table 7. Differential expression analysis comparing young *NMU-/-* to young wildtype animals across organs. Each organ is in a separate sheet.**

**Supplementary Table 8. Differential expression analysis comparing old *NMU-/-* to old wildtype animals across organs. Each organ is in a separate sheet.**

**Supplementary Table 9. Pathway enrichment analysis comparing old *NMU-/-* to old wildtype animals across organs.** Including only GO terms with padj<0.1. GO terms up with *NMU-/-* are indicated reported with charge: ‘up’. Each organ is in a separate sheet.

**Supplementary Table 10. Gene set enrichment analysis comparing old *NMU-/-* to old wildtype animals across organs. Including only GO terms with padj<0.1 and ≥4 leading edge genes.**

**Supplementary Table 11. Immune cell quantification.**

**Supplementary Table 12. Census data for all killifish used in lifespans displayed in Figure 4 and Extended Data Figure 9.**

**Supplementary Figure 1. Uncropped Western blot images.** Uncropped and unprocessed scans of the western blots shown in **Extended Data Fig. 15b**, probed for phosphorylated AMPK (p-AMPK), total AMPK, phosphorylated S6 ribosomal protein (p-S6), total S6, and α-tubulin (loading control) from liver lysates of 1-month old wildtype (n = 6) and *NMU* knockout (n = 6) animals.

## Supplementary Figures

**Extended Data Figure 1.**
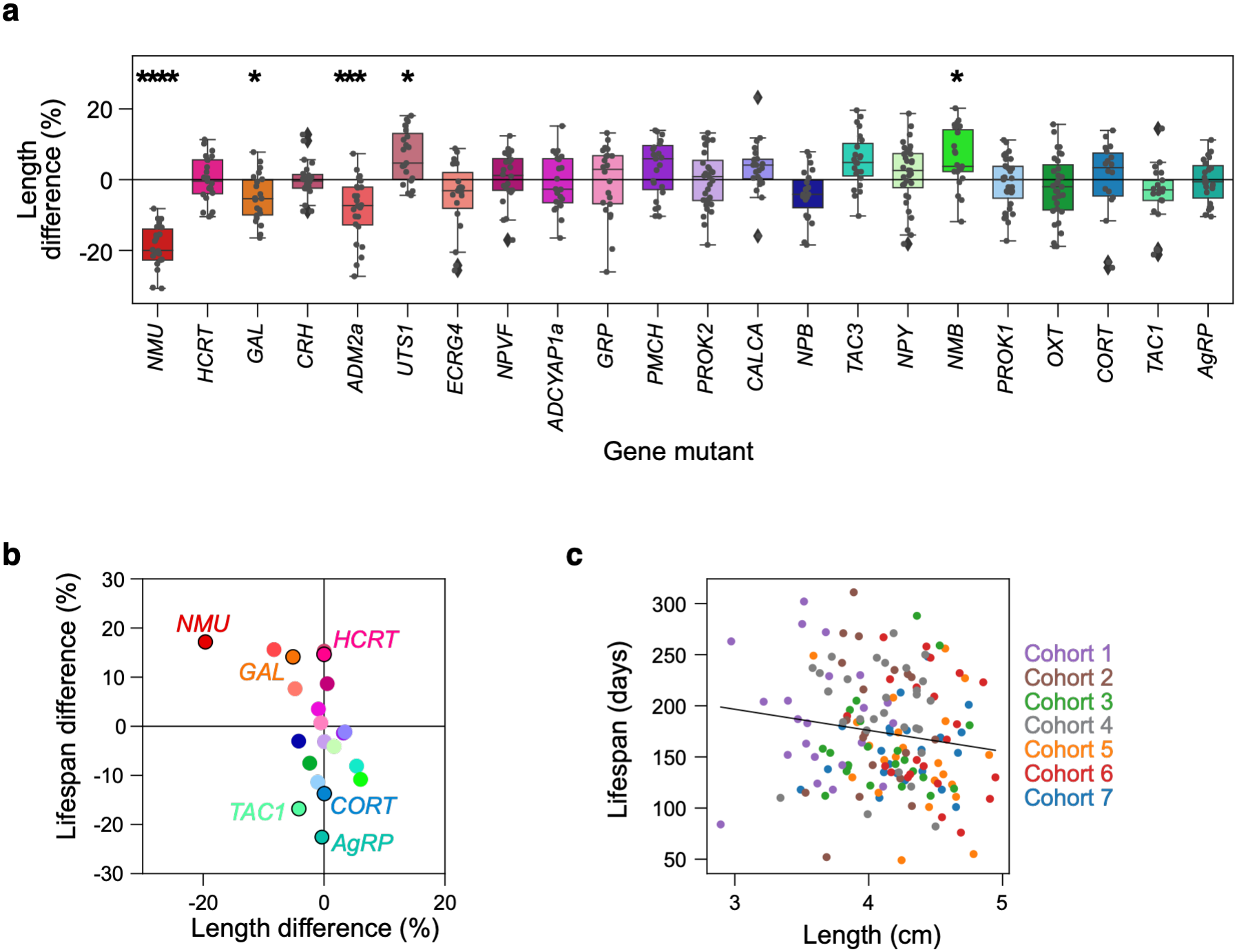
The impact of killifish body length at sexual maturity on lifespan. **a**, Male killifish body length at 4 weeks of age; the percent difference in length of each genotype is normalized to their age-matched wildtype control group. Box plot with the box representing the quartiles of the data (25^th^, 50^th^, and 75^th^ quartile) and whiskers showing the rest of the distribution except for outliers determined using the Tukey method (indicated by diamond marker). Each point is an individual animal. Unless otherwise noted, at least n = 23 male animals per genotype were enrolled for lifespan and length difference assessment. Statistical significance was calculated using an unpaired One-Way ANOVA with Dunnett’s post-hoc test comparing each set of genotypes to their matched wildtype control group. **b**, Correlation between the percent difference in length and lifespan of each mutant genotype compared with its age-matched wildtype control group. **c**, Correlation of the body length of male wildtype killifish at 4 weeks of age and lifespan (Spearman correlation = −0.15; *P* = 0.054). These data include wildtype male killifish across 7 rolling cohorts (n = 161 male wildtype animals).

**Extended Data Figure 2.**
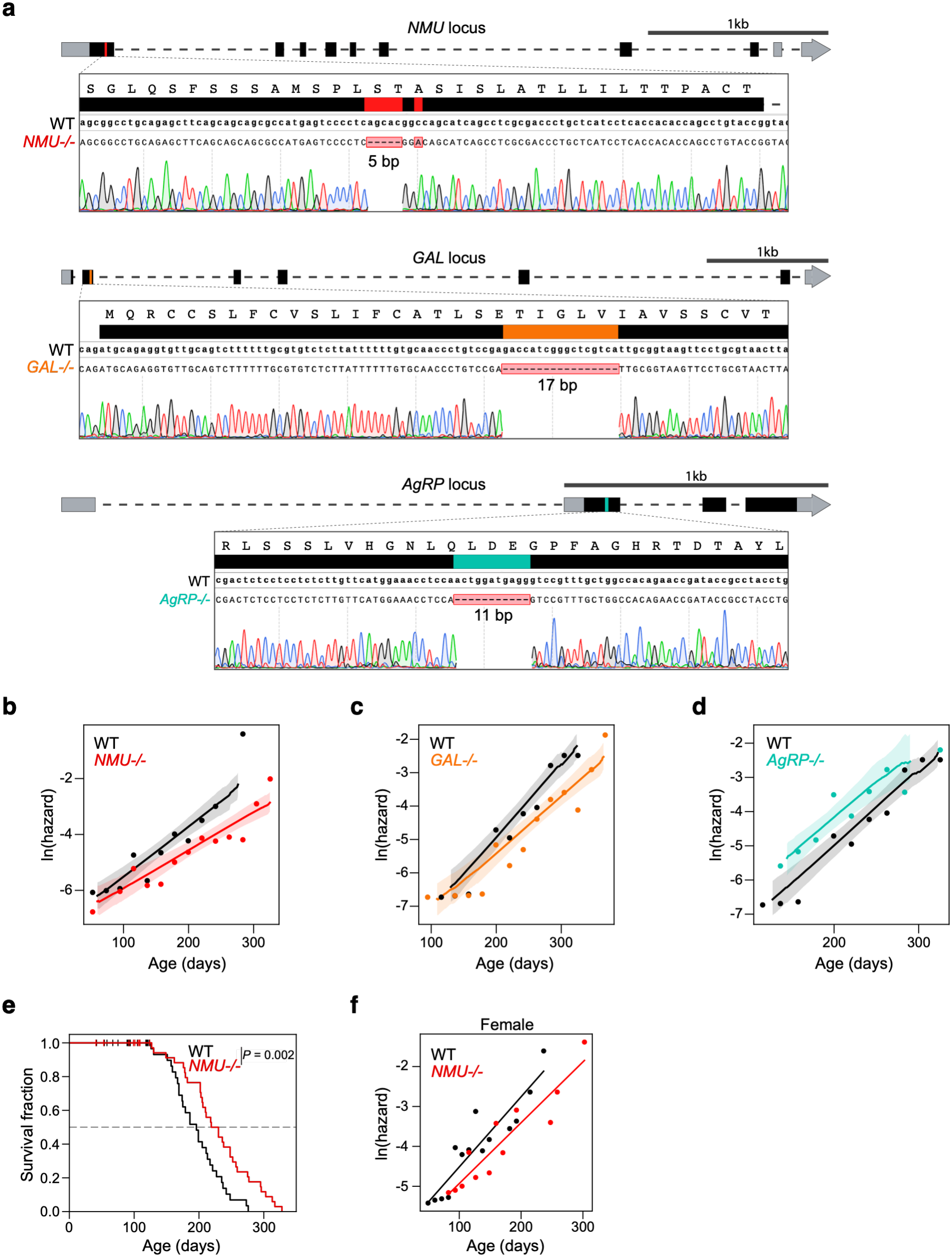
Human-conserved neuropeptide knockouts alter age-dependent mortality rates and lifespan. **a**, Schematic of *NMU*, *GAL*, and *AgRP* loci in the killifish genome showing the nucleotide sequences of the knockout alleles (compared to wildtype alleles), as determined by Sanger sequencing following PCR amplification of the region encompassing the introduced frameshift mutation of homozygous knockout animals (F2). **b**-**d**, Sensitivity analysis of mortality rate estimation to binning choice plotting natural logarithm of the estimated hazard as a function of age comparing wildtype and *NMU* knockout (**b**), *GAL* knockout (**c**), and *AgRP* knockout (**d**) animals (**Supplementary Table 4**). Hazard estimates were calculated across age using multiple bin widths (10–24 days). Individuals were resampled with replacement (200 bootstrap replicates), and, for each genotype, unweighted linear regressions of ln(hazard) against interval midpoint were fitted with intervals containing at least one death. Visualization shows median fitted ln(hazard) values and 10–90^th^ percentile ranges calculated across bootstrap-replicate and bin-width combinations. Points show hazard estimates calculated in 20-day age bins (unbootstrapped dataset). **e**, *NMU* knockout and wildtype lifespan censoring all deaths occurring before 125 days of age resulted in a significant 15% lifespan extension with *NMU* knockout. Vertical markers indicate censored animals. *P*-values represent log-rank Mantel–Cox test. (**f**) Natural logarithm of the estimated hazard as a function of age comparing wildtype and *NMU* knockout female animals. Hazard estimates were calculated in 11-day age bins. Solid lines indicate linear least-squares regression fits for each genotype.

**Extended Data Figure 3.**
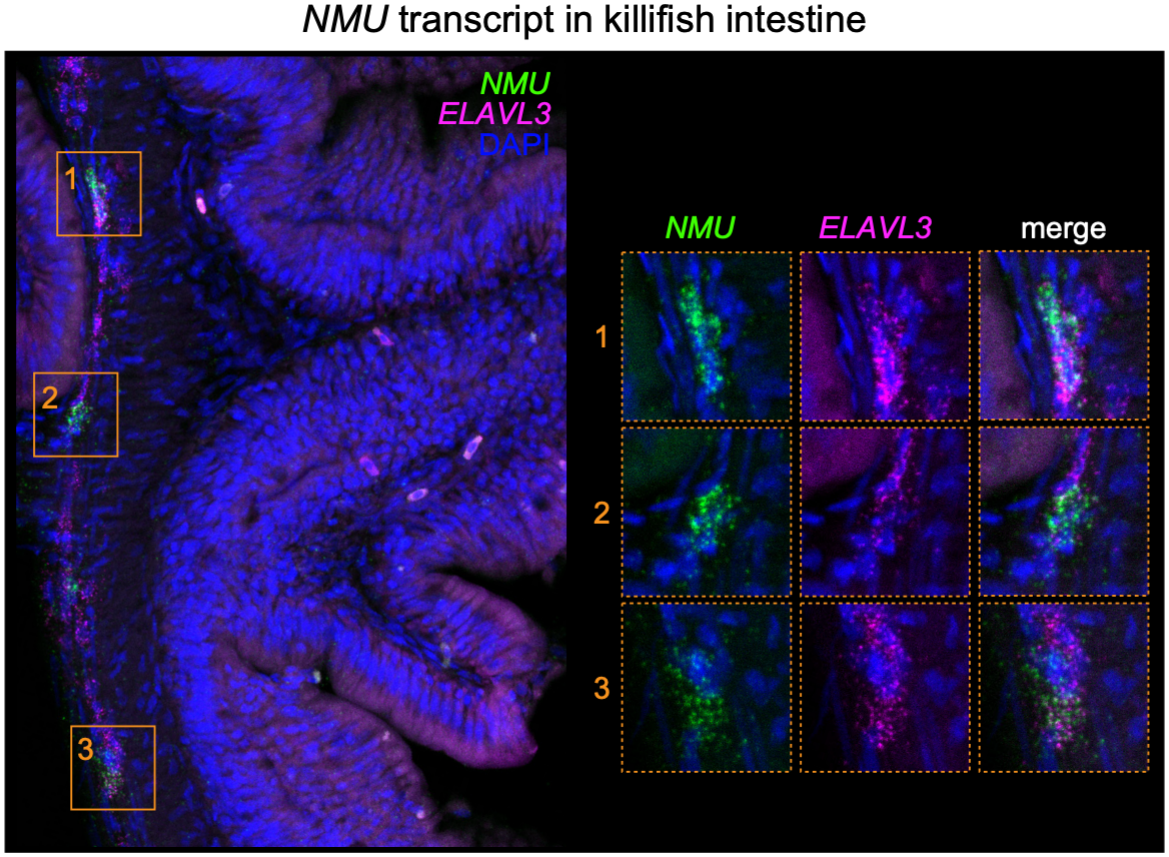
Expression of *NMU* in the killifish intestine. *In situ* hybridization (via HCR) of the intestine of an adult 2-month-old wildtype female animal. Neurons of the enteric nervous system are indicated by the transcript labeling of the pan-neuronal marker gene *ELAVL3* (magenta; which encodes the HuC protein). A subpopulation of *ELAVL3*+ neurons also expresses the *NMU* transcript labeled green. Insets 1, 2, and 3 provide examples of *ELAVL3*+ and *NMU*+ neurons.

**Extended Data Figure 4.**
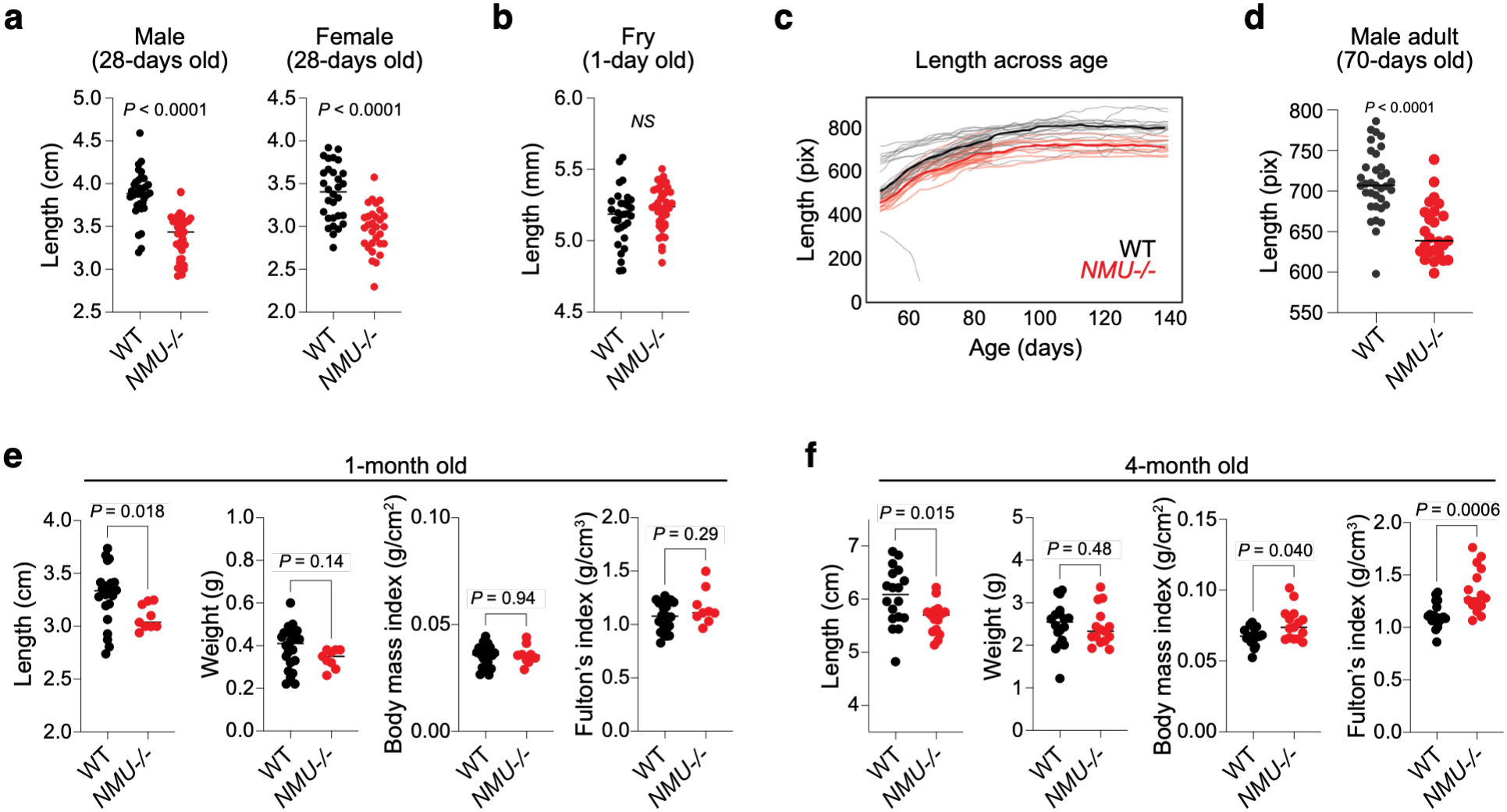
*NMU* knockout animals exhibit reduced growth and altered metabolic physiology. **a**, Male and female killifish body length at 4 weeks of age; the difference in length of *NMU* knockout animals (n = 30) is compared to their age-matched wildtype control group (n = 30). **b**, Length measurement of *NMU* knockout (n = 30) and age-matched WT animals (n = 30) 1 day after hatching (1-day-old fry). **c**,**d**, Wildtype and *NMU* knockout animals were individually housed, monitored by video recording, and fed 7-times a day by automated feeders. **c**, Continuous length measurement of wildtype (n = 36) and *NMU* knockout (n = 25) animals’ after sexual maturity using behavioral tracking system. **d**, Average length measurement of wildtype and *NMU* knockout animals at 70-days old. **a**, **b**, **d**, Line indicates mean. Each point is an individual animal. Statistical-significance was calculated using an unpaired nonparametric Mann–Whitney test comparing *NMU* knockout to wildtype control group. **e**-**f**, Measurement of body length and weight and calculation of body mass index and Fulton’s index comparing wildtype and *NMU* knockout 1-month old (**e**) (1-month old: wildtype, n = 22; *NMU* knockout, *n* = 9) and 4-month old (**f**) (4-month old: wildtype, n = 18; *NMU* knockout, *n* = 15). **e**-**f** Line indicates median. Each point is an individual animal. Statistical-significance was calculated using an unpaired nonparametric Mann–Whitney test comparing *NMU* knockout to wildtype control group.

**Extended Data Figure 5.**
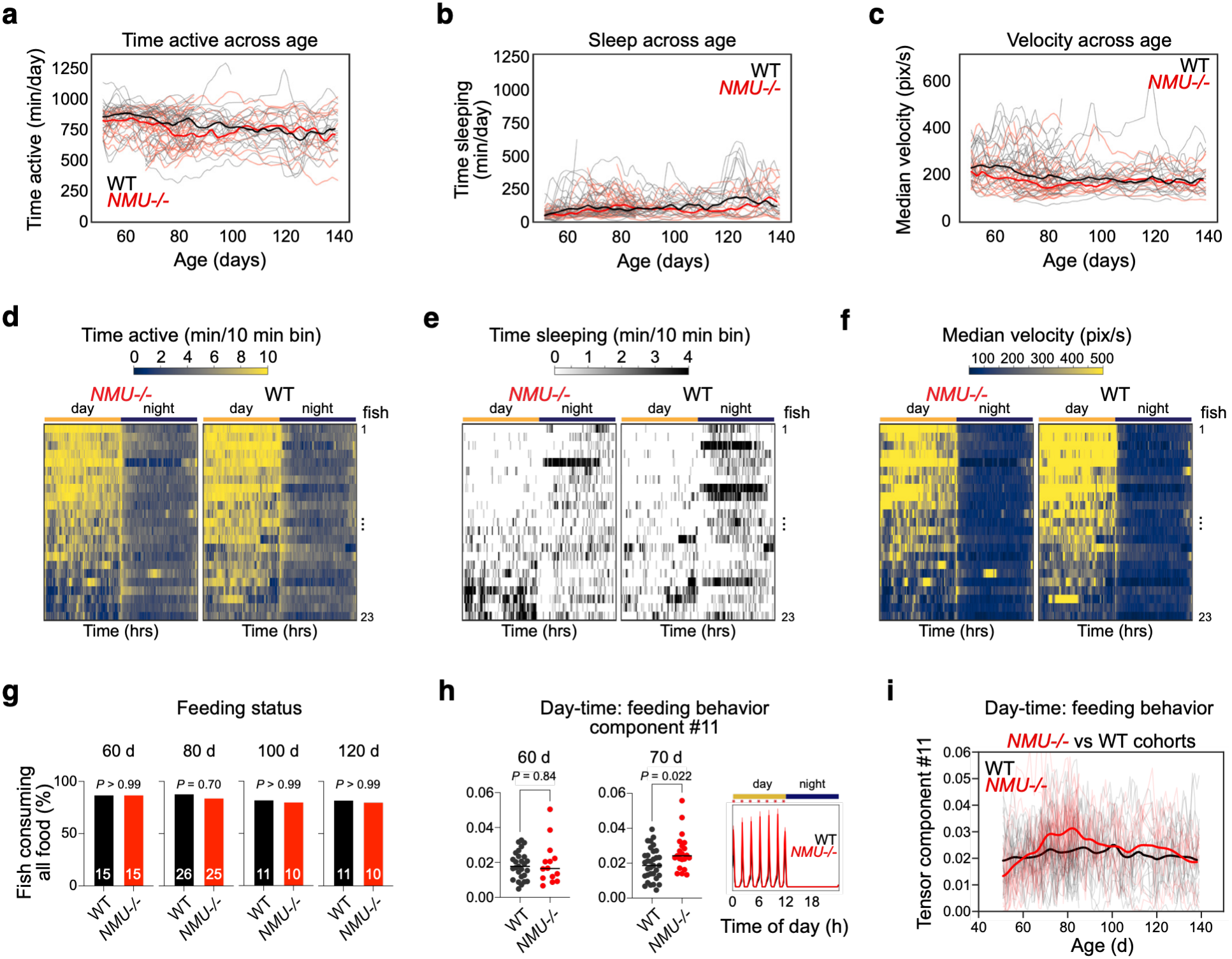
*NMU* knockout animals display no overt differences in activity, sleep, velocity, or feeding from wildtype animals. **a-i**, Wildtype and *NMU* knockout male animals were individually housed, monitored by video recording, and fed 7 times a day by automated feeders. Continuous monitoring of activity level (**a**), sleep (**b**), and velocity (**c**) in 51-139 day old WT (n = 36) and *NMU* knockout animals (n = 25). **d-f**, Heatmaps displaying activity (**d**), sleep (**e**), and velocity (**f**) at 70 days of age for 23 wildtype and 23 *NMU* knockout male animals. Day and night are marked above each heatmap. **g**, Proportion of wildtype and *NMU* knockout animals completing all seven meals at 60, 80, 100, and 120 days of age. Meal completion was defined as consumption of more than 70% of the available food within 4 min of food delivery. Scoring was performed in a genotype-blinded manner. **h**, Comparing wildtype and *NMU* knockout feeding behavior tensor component (left) individual animal weighting at both 60 days and 70 days (line indicates mean and each point represents an individual animal); and (right) mean +/- s.e.m. for age-factor weights by time-of-day factor for the *NMU* knockout (red) vs. wildtype (black) animals. **i**, Feeding behavior tensor component in both wildtype and *NMU* knockout animals across age.

**Extended Data Figure 6.**
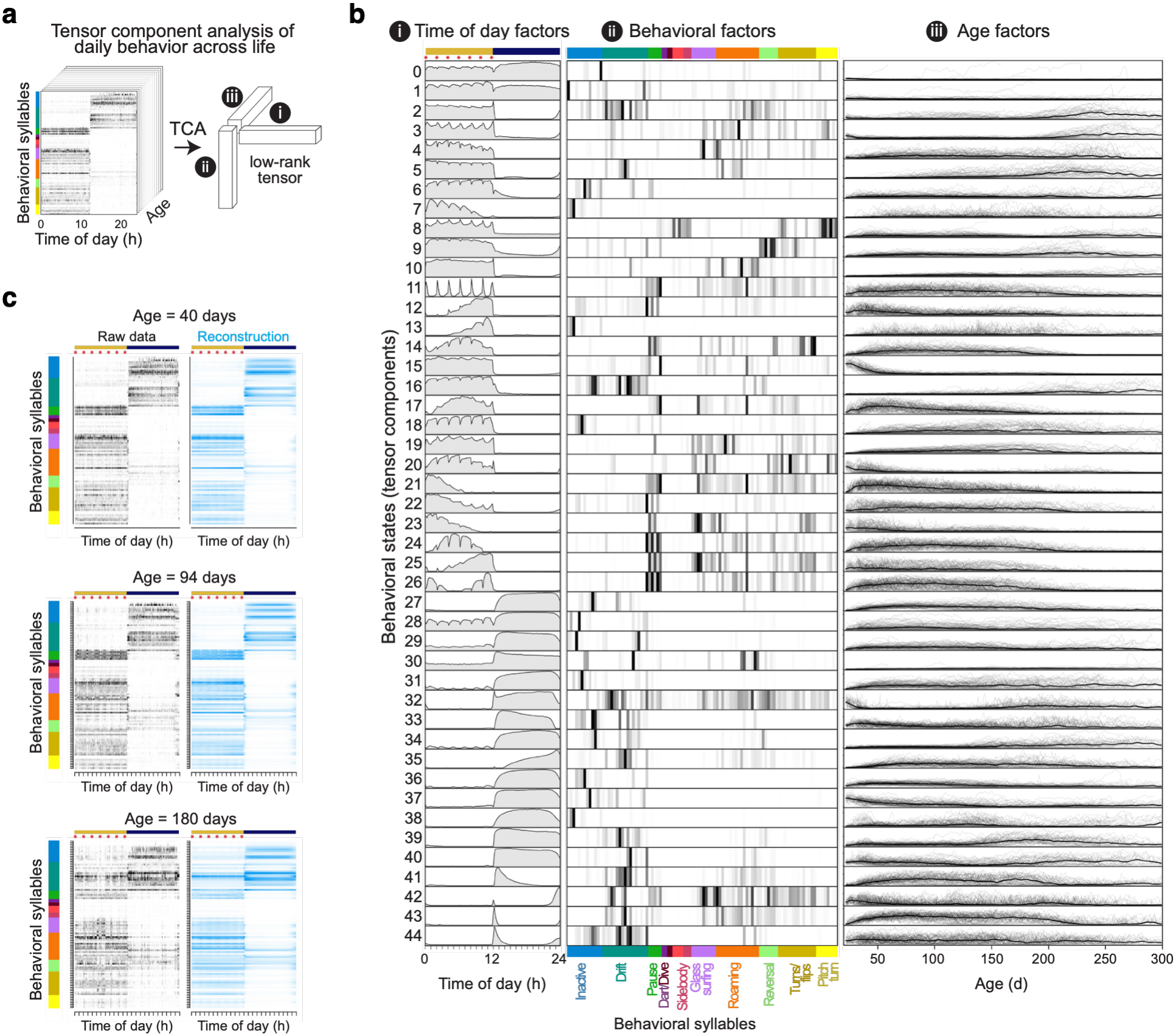
Tensor component model of behavior. **a**, Schematic of TCA setup to investigate behavioral syllable use across age. TCA approximates the behavioral syllable data as a sum of outer products of three vectors: (i) time-of-day factors (i.e., when throughout the 24-h cycle the component happens), (ii) behavioral-syllable factors (i.e., what combination of behavioral syllables are used for the component) and (iii) age factors (i.e., how the weighting of the component changes with age). This analysis groups behavioral syllables commonly used together with specific temporal dynamics throughout the circadian cycle to build more complex behavioral states (tensor component), providing a structure for comparison across ages. **b**, Trained 45-Tensor Component model showing (i) time-of-day, (ii) behavioral-syllable, and (iii) age factors for each behavioral state (tensor component). Each row represents a distinct tensor component which together add up to reconstruct the raw behavioral syllable data. Time-of-day factors indicate in grey shading when each tensor component is used over the 24-h cycle. The behavioral-syllable factors show heatmaps indicating the weighting of behavioral syllables used for a given tensor component with the behavioral syllables grouped based on similarity along the x-axis. Age factors show weighting of each factor over age, with each thin line representing the trajectory of a single animal and bold line indicating the mean trajectory. **c**, Comparison of raw vs. TCA reconstructed syllable data (blue) for three randomly selected days showing that the low dimensional TCA model does a good job of reconstructing the raw data. Throughout figure, red asterisks indicate feeding times; light/dark cycle is indicated by yellow/blue bar.

**Extended Data Figure 7.**
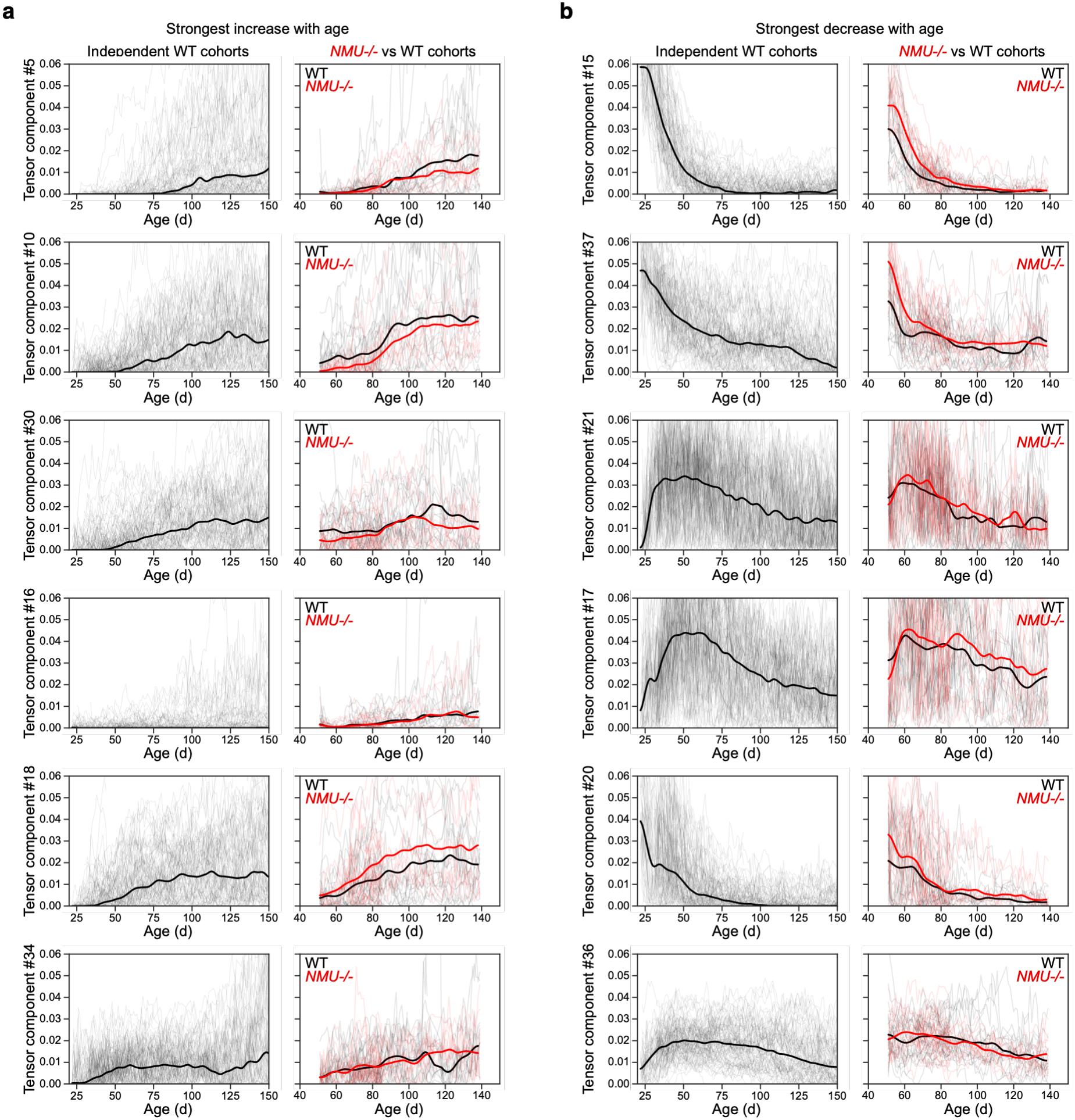
Age-associated tensor component trajectories in *NMU* knockout and wildtype animals. Tensor components showing the strongest increases with age (**a**) and tensor components showing the strongest decreases with age (**b**). For each component, left panels show age-dependent trajectories across independent wildtype cohorts (n = 95; right), whereas right panels compare wildtype (black) and *NMU* knockout (red) animals. Thin lines represent trajectories from individual animals, and bold lines show the corresponding mean.

**Extended Data Figure 8.**
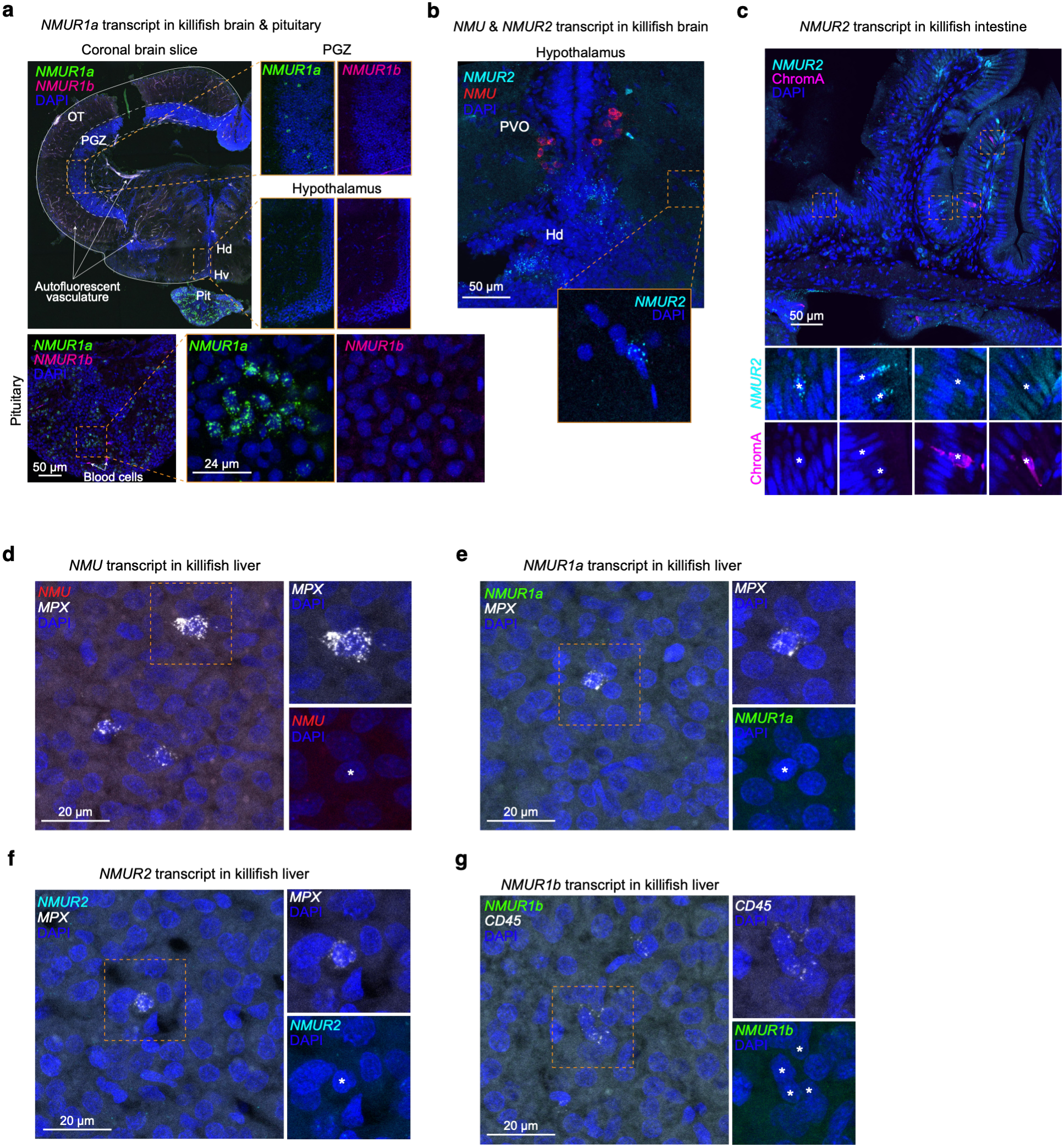
Expression pattern of *NMU* receptors in the killifish brain, pituitary, intestine, and liver. **a,** Representative HCR images with DAPI staining of coronal brain and pituitary sections from a 1-month-old wildtype female. Left, overview of *NMUR1a* transcript expression (green) and *NMUR1b* transcript expression (magenta) in a coronal brain section. Animal was not perfused and autofluorescent vasculature is visible in all channels. Right, inset show higher-magnification views of the boxed region in the periventricular gray zone (PGZ; top) and hypothalamus (bottom) with *NMUR1a* and *NMUR1b* channels shown separately; DAPI is shown in blue. Bottom, pituitary section and higher-magnification view of the boxed region with *NMUR1a* and *NMUR1b* channels shown separately. *NMUR1a*-positive cells were seen in PGZ and pituitary but not in the hypothalamus while no positive *NMUR1b* signal is observed across regions. **b**, Representative multiplexed HCR images with DAPI staining of a coronal brain section of the dorsal hypothalamus from a 1.5-month-old wildtype female staining *NMU* (red) and *NMUR2* (cyan) transcript expression. *NMU*- and *NMUR2*-positive cells were detected in distinct cells of the hypothalamus. Inset shows *NMUR2* transcripts associated with an individual DAPI-stained cell. **c**, Representative image of intestinal villi from a 1.5-month-old wildtype female labeled by HCR for *NMUR2* transcript (cyan) and by immunofluorescence for chromogranin A (ChromA; magenta), an intestinal secretory-cell marker, with DAPI counterstaining (blue). Lower panels show higher-magnification split-channel views of the boxed regions. Asterisks mark corresponding *NMUR2*-expressing or ChromA-positive cells across channel views. **d**–**g**, Representative *in situ* hybridization images obtained by multiplexed HCR in liver sections from a 4-month-old wildtype male. Sections were stained for (**d**) *NMU* (red) and *MPX* (white; neutrophil marker), (**e**) *NMUR1a* (green) and *MPX* (white), (**f**) *NMUR2* (cyan) and *MPX* (white), or (**g**) *NMUR1b* (green) and *CD45* (white; leukocyte marker). Insets show higher-magnification views of the boxed *MPX*- or *CD45*-positive cells, with the immune-cell marker and *NMU* or *NMU* receptor channels shown separately; DAPI is shown in blue. Asterisks mark the positions of the corresponding immune cells in the *NMU* or NMU receptor channel views. No *NMU* or *NMU* receptor transcripts were detected in the marked hepatic immune cells.

**Extended Data Figure 9.**
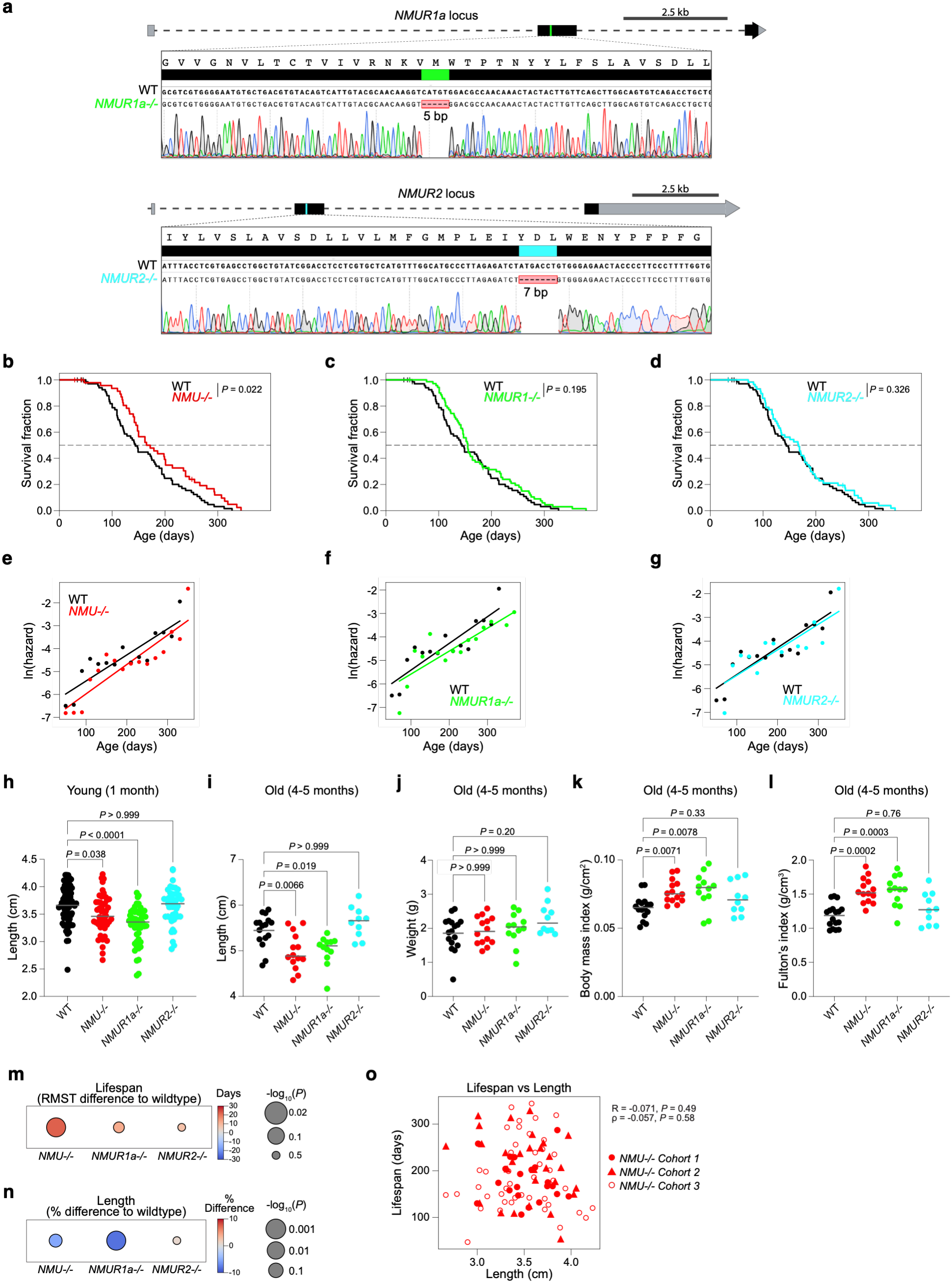
*NMUR1a* knockout, but not *NMUR2* knockout, recapitulates the growth phenotypes of *NMU* knockout animals. **a**, Schematic of *NMUR1a* and *NMUR2* loci in the killifish genome showing the nucleotide sequence of the knockout alleles (compared to wildtype alleles), as determined by Sanger sequence following PCR amplification of the region encompassing the introduced frameshift mutation in the second exon of homozygous knockout animals (F2). **b-d,** Impact of (**b**) *NMU* knockout, (**c**) *NMUR1a* knockout, and (**d**) *NMUR2* knockout on lifespan (**Supplementary Table 12**) of male animals (n = 71 wildtype; n = 48 *NMU* knockout; n = 71 *NMUR1a* knockout; n = 58 *NMUR2* knockout). *NMU* knockout resulted in a 15% median lifespan extension (*P* = 0.022, log-rank Mantel–Cox test). *NMUR1a* knockout resulted in a modest (non-significant) 8% median lifespan extension (*P* = 0.195 log-rank Mantel–Cox test). *NMUR2* knockout did not result in a significant change in lifespan (*P* = 0.326 log-rank Mantel–Cox test). Vertical markers indicate censored animals. **e-g**, Natural logarithm of the estimated hazard as a function of age comparing wildtype and *NMU* knockout (**e**), *NMUR1a* knockout (**f**), and *NMUR2* knockout (**g**) animals. Hazard estimates were calculated in 20-day age bins. Solid lines indicate linear least-squares regression fits for each genotype. **h**, Body length measurement of *NMU* knockout (n = 48), *NMUR1a* knockout (n = 71), *NMUR2* knockout (n = 58) and wildtype (n = 71) in young (1-month old) animals. Measurement of body length (**i**) and weight (**j**) and calculation of body mass index (**k**) and Fulton’s index (**l**) in an independent cohort of animals, comparing *NMU* knockout (n = 14), *NMUR1a* knockout (n = 12), *NMUR2* knockout (n = 10) and wildtype (n = 17) old (4-5 months old) animals. **h**-**l**, Line indicates median. Each point is an individual animal. Statistical-significance was calculated using the Kruskal–Wallis test followed by Dunn’s multiple-comparisons test, comparing each knockout genotype with the matched wildtype control. **m**, Restricted mean survival time (RMST) difference between knockout and wildtype for *NMU* knockout, *NMUR1a* knockout, and *NMUR2* knockout with red indicating lifespan extension and blue indicating lifespan shortening relative to wildtype. **n**, Percent difference in body length at 1-month old between knockout and wildtype for *NMU* knockout, *NMUR1a* knockout, and *NMUR2* knockout in the same cohort as in **m**, with red indicating body length larger than wildtype and blue indicating body length less than wildtype. **o**, Relationship between body length at 1 month of age and eventual lifespan of male *NMU* knockout killifish over 3 independent lifespan cohorts (Spearman correlation coefficient ρ = −0.057, *P*-value = 0.58; Pearson correlation coefficient R = −0.071, *P*-value = 0.49; n = 95 male *NMU* knockout animals). Different symbols represent distinct lifespan cohorts.

**Extended Data Figure 10.**
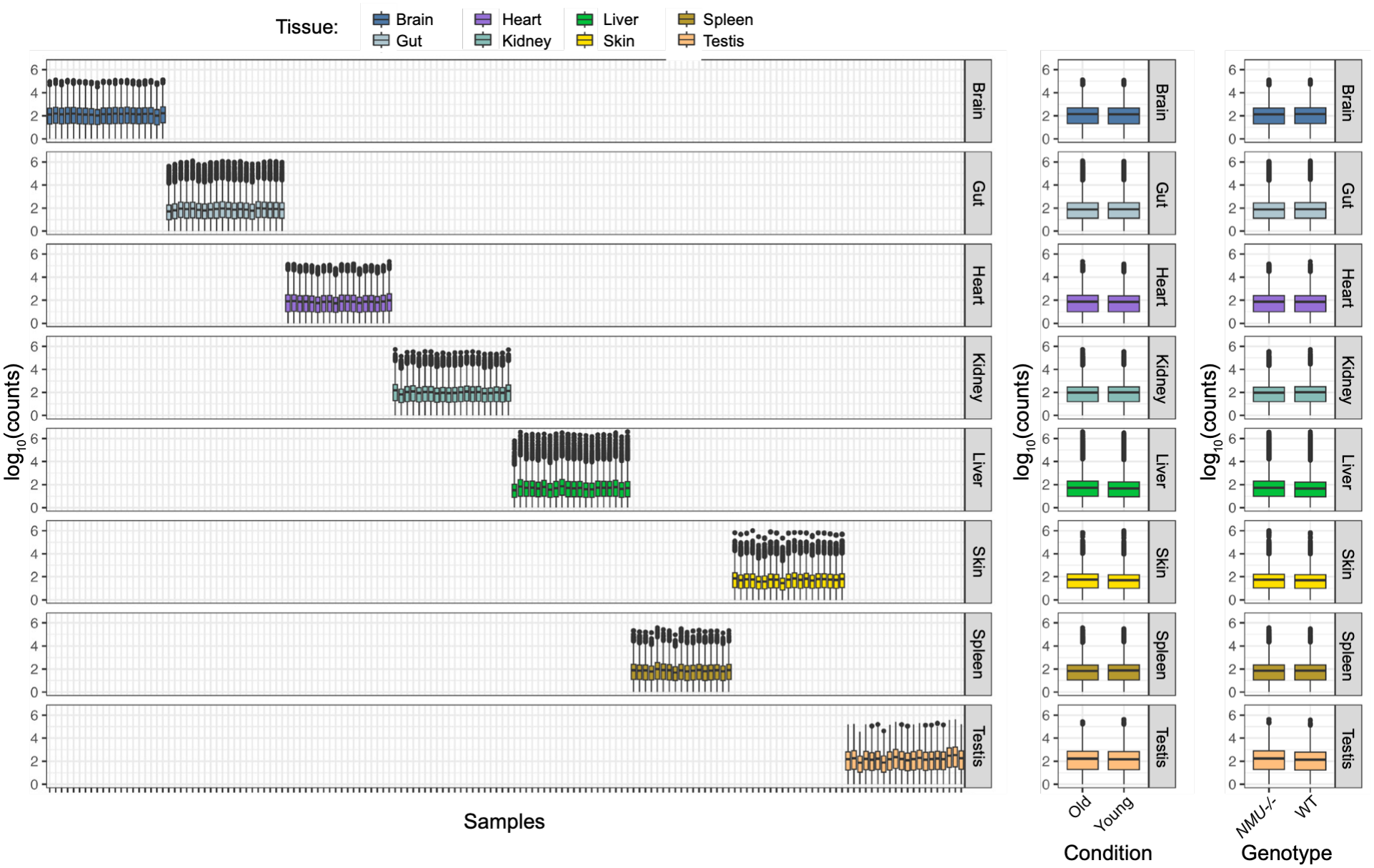
Total gene expression for multiple organs from young and old wildtype and *NMU* knockout animals. Gene expression counts are shown across each sample and each organ (left). Gene expression counts between young and old animals (middle) and between wildtype and *NMU* knockout animals (right) across each organ.

**Extended Data Figure 11.**
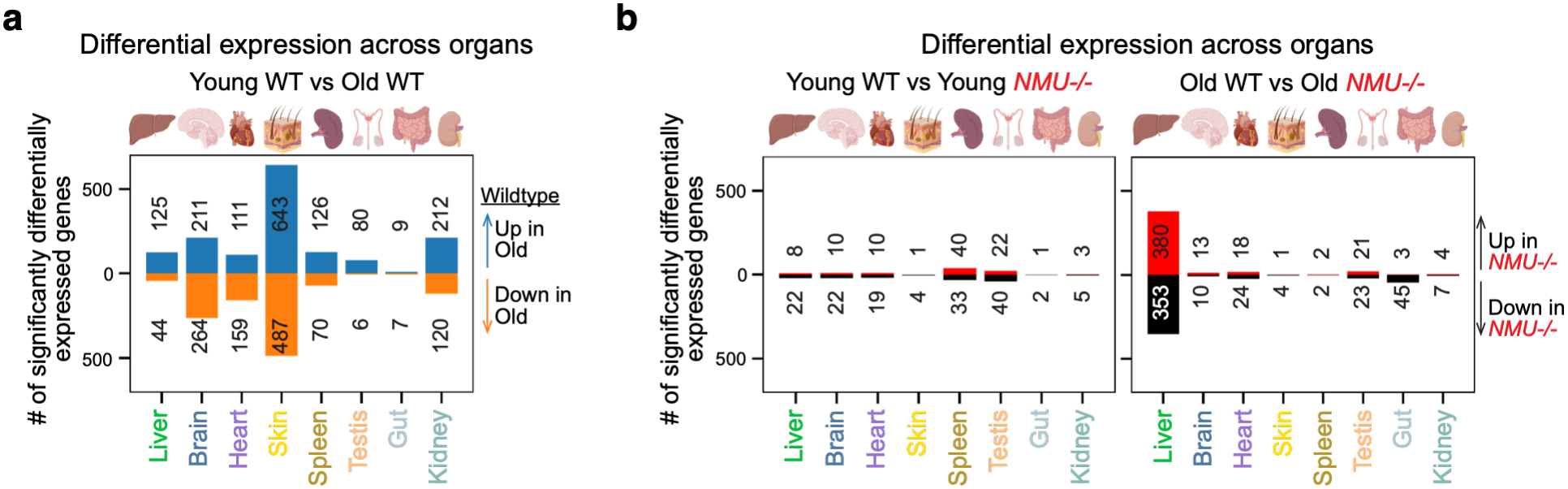
Significantly differentially expressed genes between wildtype and *NMU* knockout. **a**, Number of significantly differentially expressed genes between young and old wildtype animals across organs (FDR-adjusted *P* < 0.05) (**Supplementary Table 6**). **b**, Number of significantly differentially expressed genes between *NMU* knockout and wildtype animals across organs (FDR < 0.05) at young (left; 2-months old) (**Supplementary Table 7**) and old (right; 4-months old) (**Supplementary Table 8**) timepoints (FDR-adjusted *P* < 0.05).

**Extended Data Figure 12.**
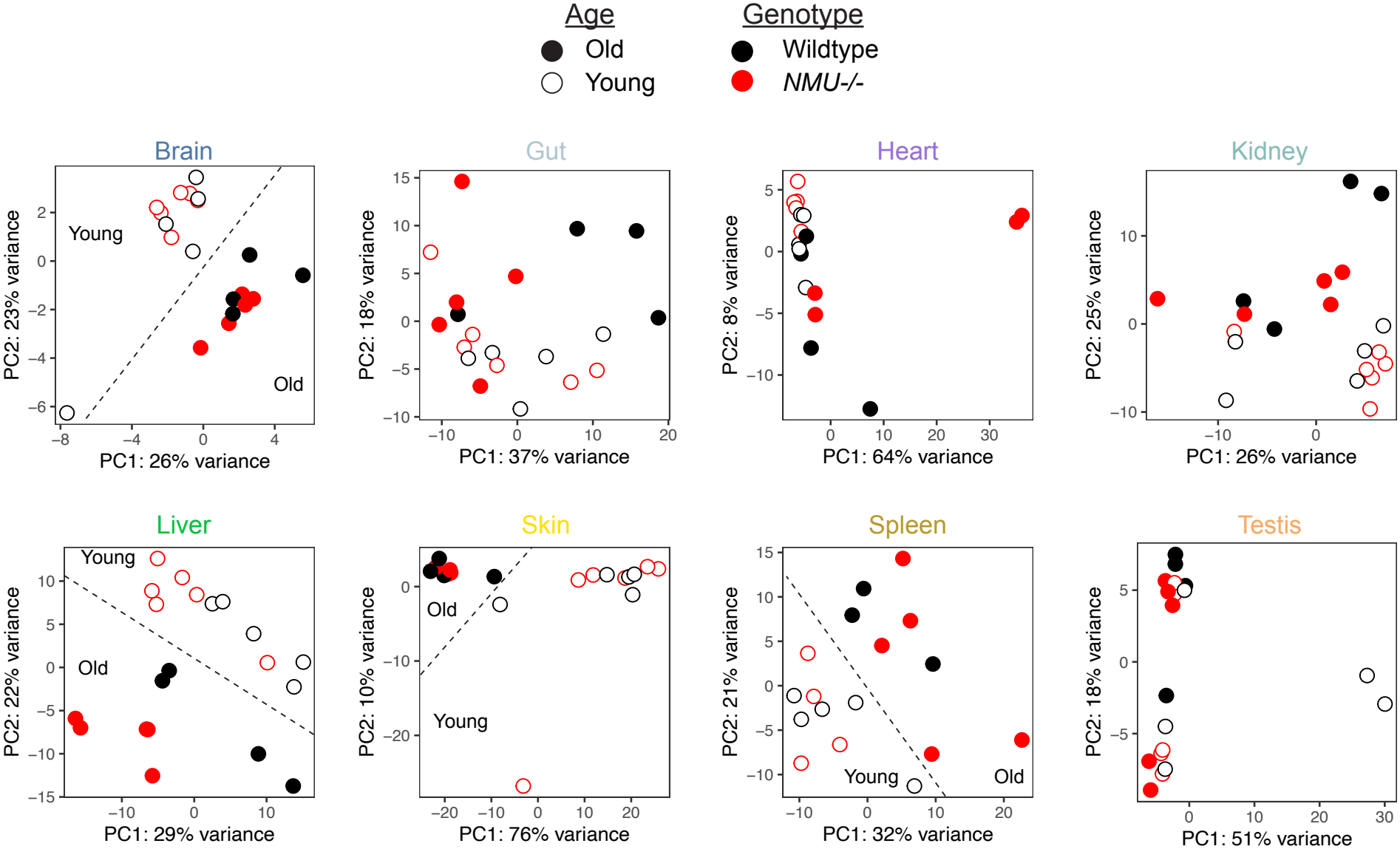
Principal component analysis of young and old wildtype and *NMU* knockout animals. Principal component analysis (PCA) after variance stabilizing transformation of counts. Each plot represents a different organ (listed above). Young (open circle), Old (filled circle), WT (black circle), and *NMU* knockout (red circle). Note that the liver plot is also shown in Fig. 4h but included here for completion.

**Extended Data Figure 13.**
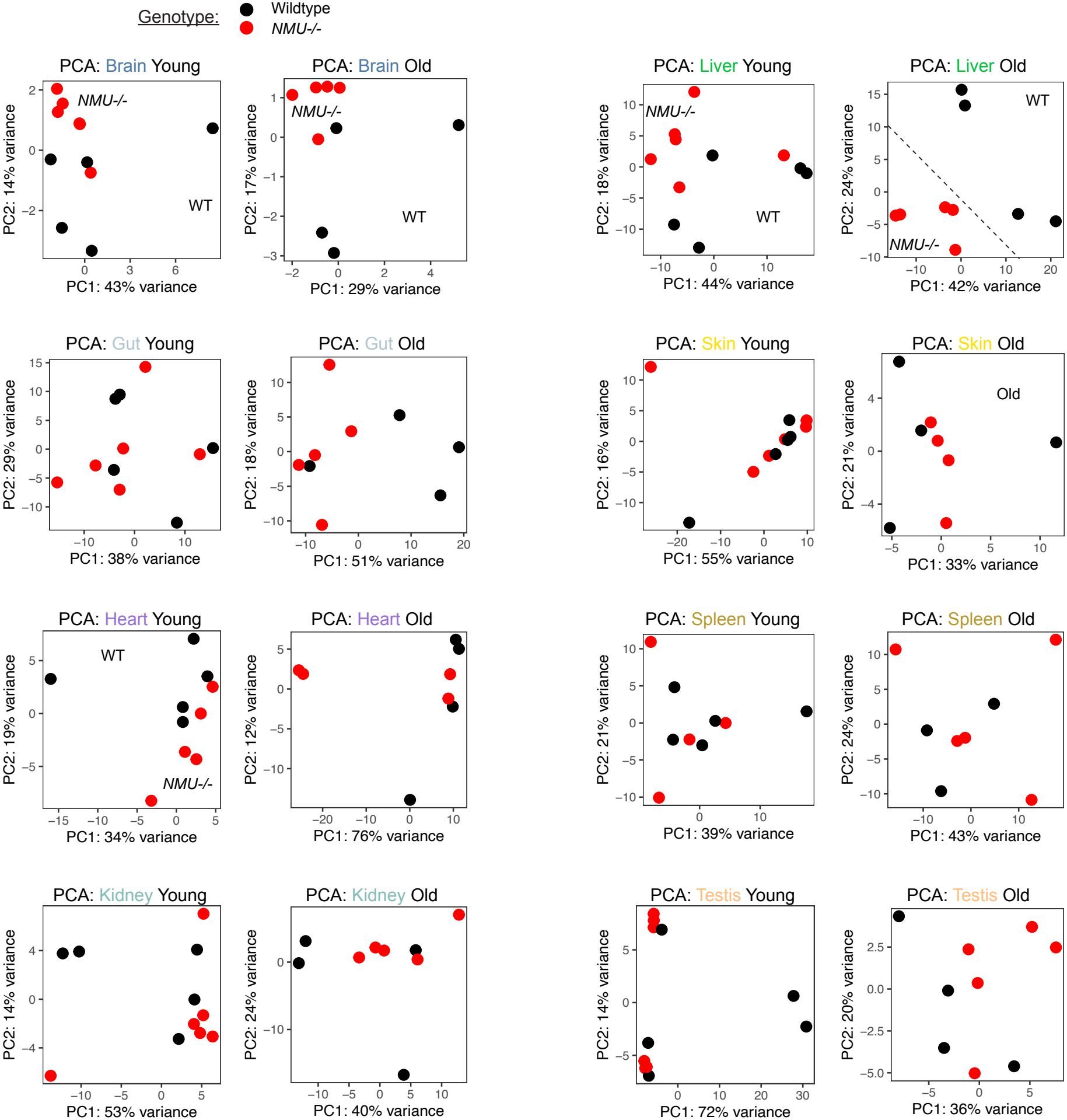
Principal component analysis focusing on the difference between wildtype or *NMU* knockout animals at either a young or old time point. Principal component analysis (PCA) after variance stabilizing transformation of counts. Each plot represents a different organ and age (listed above). WT (black circle) and *NMU* knockout (red circle).

**Extended Data Figure 14.**
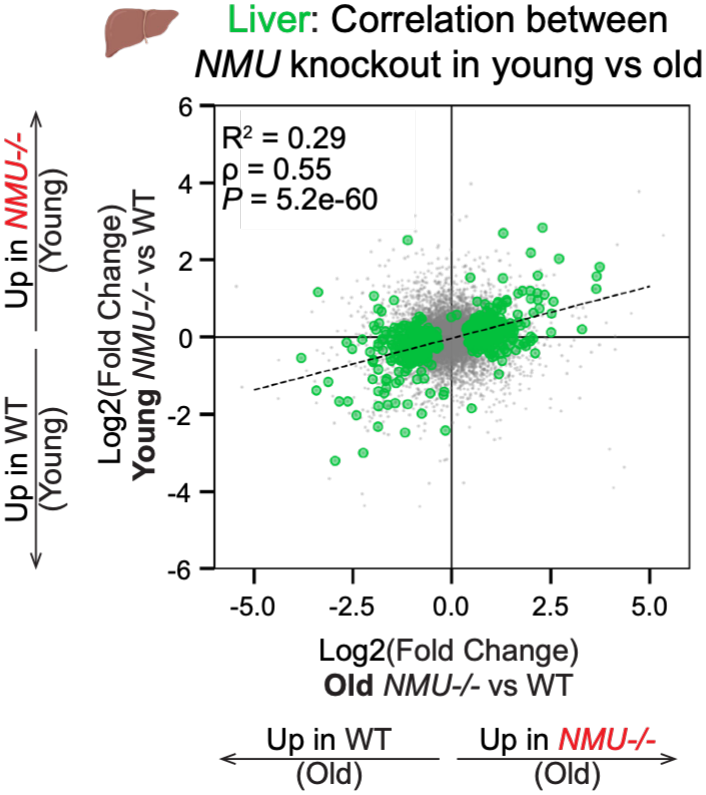
Significant positive correlation in the change in expression caused by *NMU* knockout on the liver between young and old animals. Correlation plot of Log2(Fold Change) in gene expression difference between wildtype and *NMU* knockout in the liver of young (y-axis) versus old (x-axis). Green dots represent genes that had a statistically significant difference in expression in the liver in either young or old animals between wildtype and *NMU* knockout (FDR<0.05). Spearman’s rank correlation coefficient (ρ). Dotted line represents correlation.

**Extended Data Figure 15.**
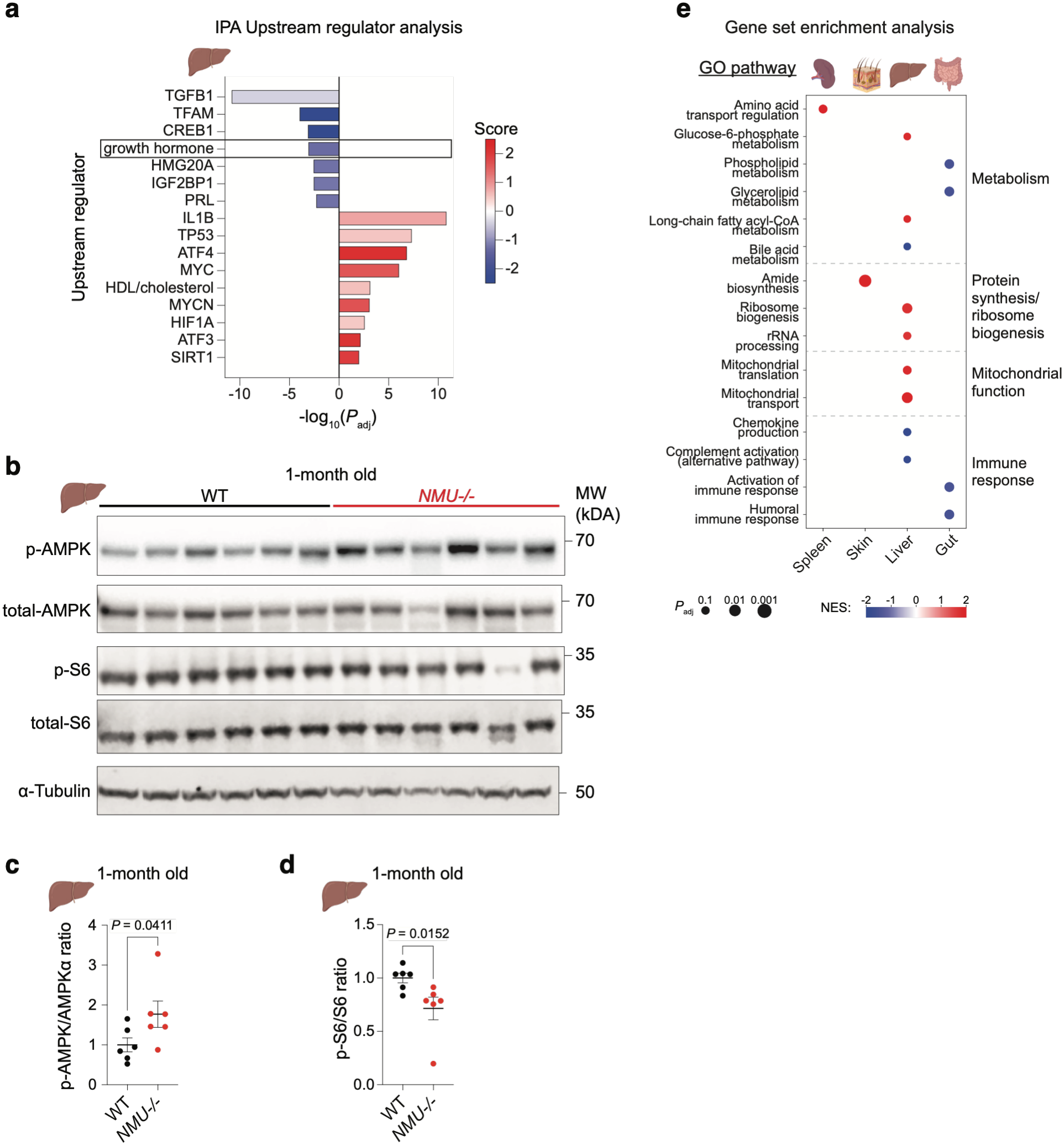
The systemic impact of *NMU* knockout. **a**, QIAGEN Ingenuity Pathway Analysis (IPA) upstream regulator analysis highlighting significant enriched upstream regulators observed in significantly differentially expressed genes in the liver comparing *NMU* knockout and wildtype animals at an old age. Red indicates upstream regulators predicted to be increased and blue indicates upstream regulators predicted to be decreased in *NMU* knockout livers. IPA predicted decreased growth hormone signaling with in *NMU* knockout livers (highlighted by a rectangle). **b**, Western blots of phosphorylated AMPK (p-AMPK), total AMPK, phosphorylated S6 ribosomal protein (p-S6) (a downstream target of mTOR signaling), total S6, and α-tubulin (loading control) from liver lysates of 1-month old wildtype (n = 6) and *NMU* knockout (n = 6) animals. Uncropped western blot images are provided in **Supplementary** Figure 1. Quantification of p-AMPK (**c**) and p-S6 (**d**) was normalized to total AMPK and total S6, respectively. **c**-**d** Line indicates median. Each point is an individual animal. Statistical-significance was calculated using an unpaired nonparametric Mann–Whitney test comparing *NMU* knockout to wildtype control group. **e**, Gene set enrichment analysis across organs comparing *NMU* knockout to wildtype highlighting significant Gene Ontology (GO)-terms (FDR adjusted *P* < 0.1; **Supplementary Table 10**).

**Extended Data Figure 16.**
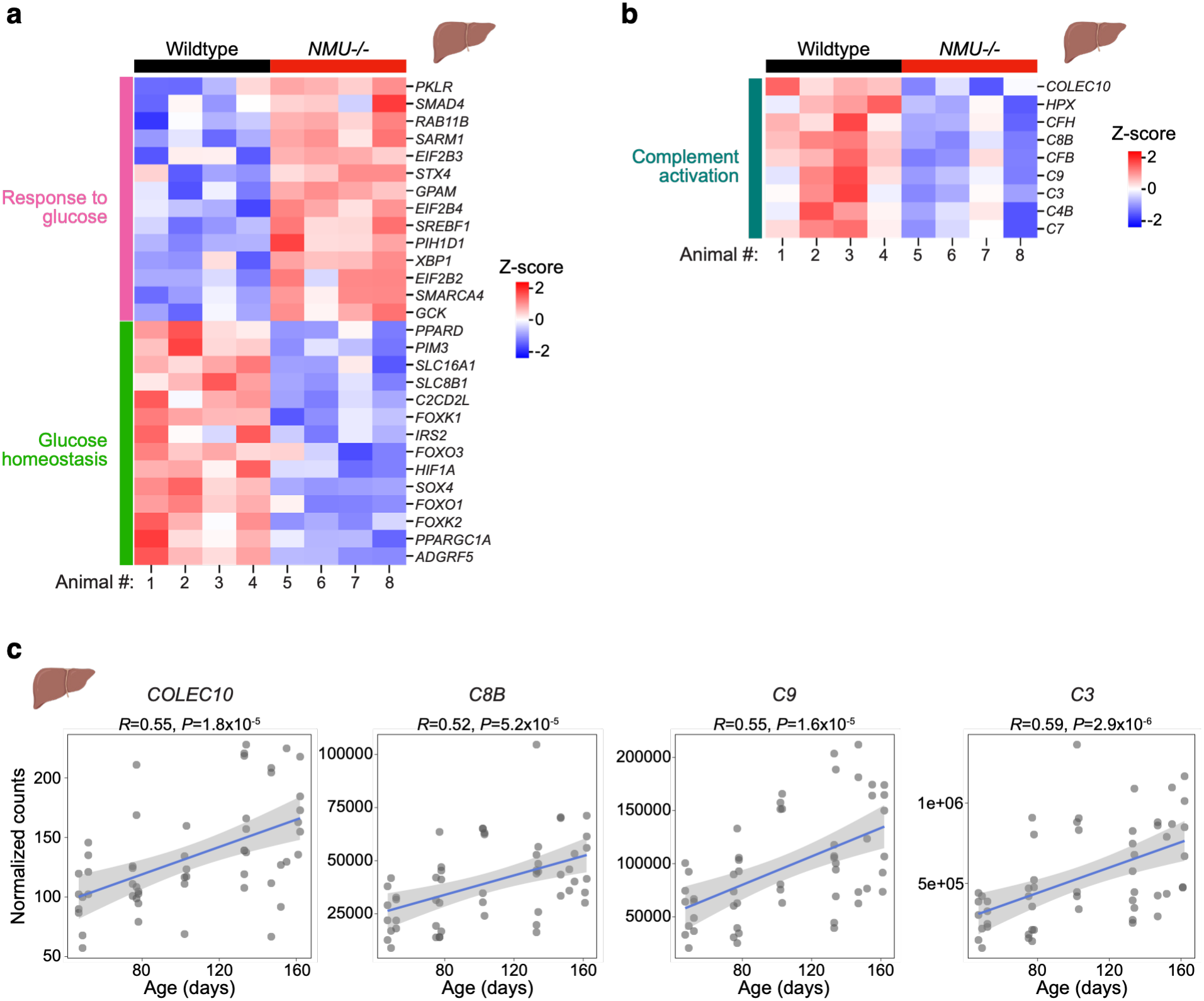
Significantly differentially expressed genes between wildtype and *NMU* knockout. Heatmap of individual genes (rows) that were significantly differentially expressed (FDR-adjusted *P*-value < 0.05) between wildtype and *NMU* knockout that are part of the following GO-terms: response to glucose, and glucose homeostasis (**a**), complement activation (**b**). Each column represents an individual wildtype (n = 4) and *NMU* knockout (n = 4) animal. **c**, Liver expression trajectories of select complement genes across age from wildtype animals (data from^115^), with Pearson correlation coefficient and *P*-value.

**Extended Data Figure 17.**
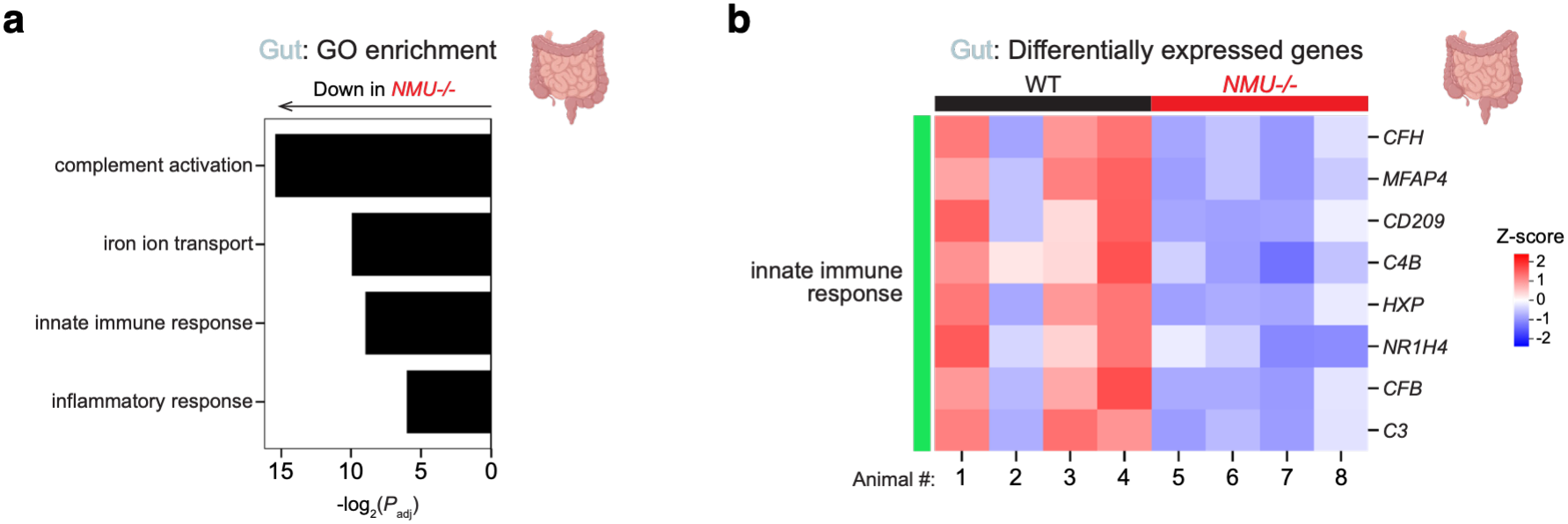
Impact of *NMU* knockout in the intestine. **a**, GO-term pathway enrichment analysis of significantly differentially expressed genes between the intestine of old wildtype and *NMU* knockout animals (FDR-adjusted *P*-value < 0.05; **Supplementary Table 9**). **b**, Heatmap of individual genes (rows) composing GO-term innate immune response. Each column represents an individual wildtype (n = 4) and *NMU* knockout (n = 4) animal.

